# Pangenome-guided population and targeted-level structural variant genotyping from long reads with SVTP

**DOI:** 10.64898/2026.12.14.773774

**Authors:** Heng Hu, Zhongjun Jiang, Tao Jiang, Hailin Feng, Guohua Wang

## Abstract

Accurate structural variant (SV) genotyping is essential for using discovered variants in population and trait analyses. At repetitive and structurally complex loci, ambiguous or reference-biased sequencing evidence makes genotyping difficult. Here we present SVTP, a method that combines local read evidence with haplotype-resolved pangenome reference to refine long-read SV genotyping. Single-sample benchmarking showed that SVTP improved genotype performance by at least 10% over existing methods, particularly at complex loci containing closely spaced SVs. In a cohort of 100 samples from the 1000 Genomes Project, SVTP achieved the highest genotype completeness and reduced runtime by 44–55% compared with state-of-the-art methods, while yielding allele-frequency distributions and population structure more consistent with genetic expectations. Moreover, SVTP enabled accurate targeted genotyping of complex polymorphic genes, including 273 challenging medically relevant genes and the *MUC* gene family. These results establish SVTP as a practical approach for pangenome-guided SV genotyping, enabling more reliable population-scale and locus-focused analyses of previously intractable SVs and offering higher-resolution for future genetic association studies.

## Introduction

Structural variants (SVs), typically defined as genomic alterations of at least 50 bp, are an important source of genetic diversity and collectively affect more genomic sequence than single-nucleotide variants (SNVs) and small indels^1, 2^. They can alter gene dosage, disrupt coding or regulatory sequences and reshape local haplotype structure^3, 4^. Understanding how SVs contribute to phenotypes and population diversity requires accurate identification of the alleles each individual carries. SV discovery and genotyping address distinct but complementary aspects of this problem: discovery identifies alternative alleles and resolves their structures, whereas genotyping determines their presence and dosage in individual genomes. At population scale, the same set of SV loci must be genotyped consistently across individuals to generate comparable genotype profiles. The resulting matrices provide the basis for estimating allele frequencies, quantifying genetic diversity and testing associations between SV and phenotypic traits^2, 3^.

Established short-read workflows support population genotyping of SNVs and indels, but extending these approaches to larger SVs remains challenging. In repetitive regions and structurally complex loci, where SVs are highly enriched, short reads provide too little sequence context to represent alleles and assign reads accurately^5^. PacBio HiFi and Oxford Nanopore Technologies (ONT) sequencing have made long-read analysis of SVs more affordable^6, 7^. Together with increasingly comprehensive SV catalogues derived from haplotype-resolved assemblies and pangenomes^5, 8^, these technologies support direct genotyping of predefined SVs from long reads.

Several approaches have consequently been developed for long-read SV genotyping. Early SV discovery tools such as Sniffles^9^ and cuteSV^10^ quantified allele-supporting evidence from alignment signatures. Dedicated force-calling methods such as cuteFC subsequently optimized genotype inference at predefined SV loci^11^. Graph-based approaches extend this framework by explicitly representing alternative alleles. SVJedi-graph aligns long reads to local variation graphs, to reduce reference-related mapping bias and improve genotyping of nearby and overlapping SVs^12^. More recently, Kanpig combines variant graphs with haplotype-level analysis to reduce misassignment among neighboring alleles and improve genotyping of individual and multi-sample SV catalogues^13^. Together, these methods have substantially advanced long-read SV genotyping by improving allele representation and the interpretation of read-level evidence.

However, even with long reads, mismatches between alignment-derived signals and catalogue-defined SV representations can make it difficult to determine whether an alternative allele is truly absent or merely lacks read support. The distinction is particularly important in population catalogues, where a locus may contain several similar or neighboring candidate alleles, many of them absent from any given individual^13, 14^. Genotypers must recover evidence for the relevant alternative allele while avoiding its misassignment to nearby variants; failure to do so can produce erroneous homozygous-reference calls, incorrect allele dosage or missing genotypes and can ultimately distort comparisons across samples. Pangenomes offer additional sequence context for addressing this problem. By retaining sequence diversity across multiple high-confidence haplotypes, pangenomes can provide allele backgrounds beyond those represented by a candidate SV and the flanking sequence of a single linear reference^8^. Previous work, including PanGenie, has shown that pangenome haplotypes can improve short-read genotyping, including in repetitive and structurally complex regions^15, 16^. These findings suggest that pangenome sequence diversity could also complement long-read evidence when local alignments are insufficient to resolve an SV genotype.

Here we present SVTP, a pangenome-guided method for genotyping SVs from long-read data. SVTP assigns local read evidence to candidate variants and uses pangenome allele sequences to reassess sites initially called homozygous reference. We first compared SVTP with existing genotypers in single-sample analyses using SV catalogs from assembly-based discovery, alignment-based discovery and multi-sample callset merging. In a large cohort, SVTP substantially reduced runtime, increased genotype completeness and improved population-genetic estimates. We also evaluated targeted SV genotyping in complex gene regions using high-confidence assembly-derived callsets. These results establish a practical framework for incorporating genome-wide sequence diversity into long-read SV genotyping and demonstrate its utility across diverse genotyping scenarios than any existing approach.

## Results

### Overview of SVTP

SVTP assigns diploid genotypes to SVs in an input VCF using long-read alignments and a coordinate-matched pangenome graph (**Fig. 1**). It groups nearby SVs into local genotyping regions and assigns each alignment-derived signal to the most compatible candidate variant based on breakpoint and length similarity. A likelihood-based model then infers an initial genotype for each candidate from its assigned SV support and local read depth. If a candidate initially classified as homozygous reference overlaps a pangenome bubble, SVTP reassesses it using k-mer concordance between recruited reads and compatible alternative haplotype paths. The recovered evidence is used to update alternative-allele support and refine genotype inference. SVTP further extends this framework to cohort-scale genotyping through an efficient multi-sample mode that shares catalogue processing, local region construction and pangenome indexing across samples. It processes multiple BAM files in a single run and directly generates a variant-by-sample genotype matrix. Detailed procedures are described in the Methods.

**Fig. 1.**
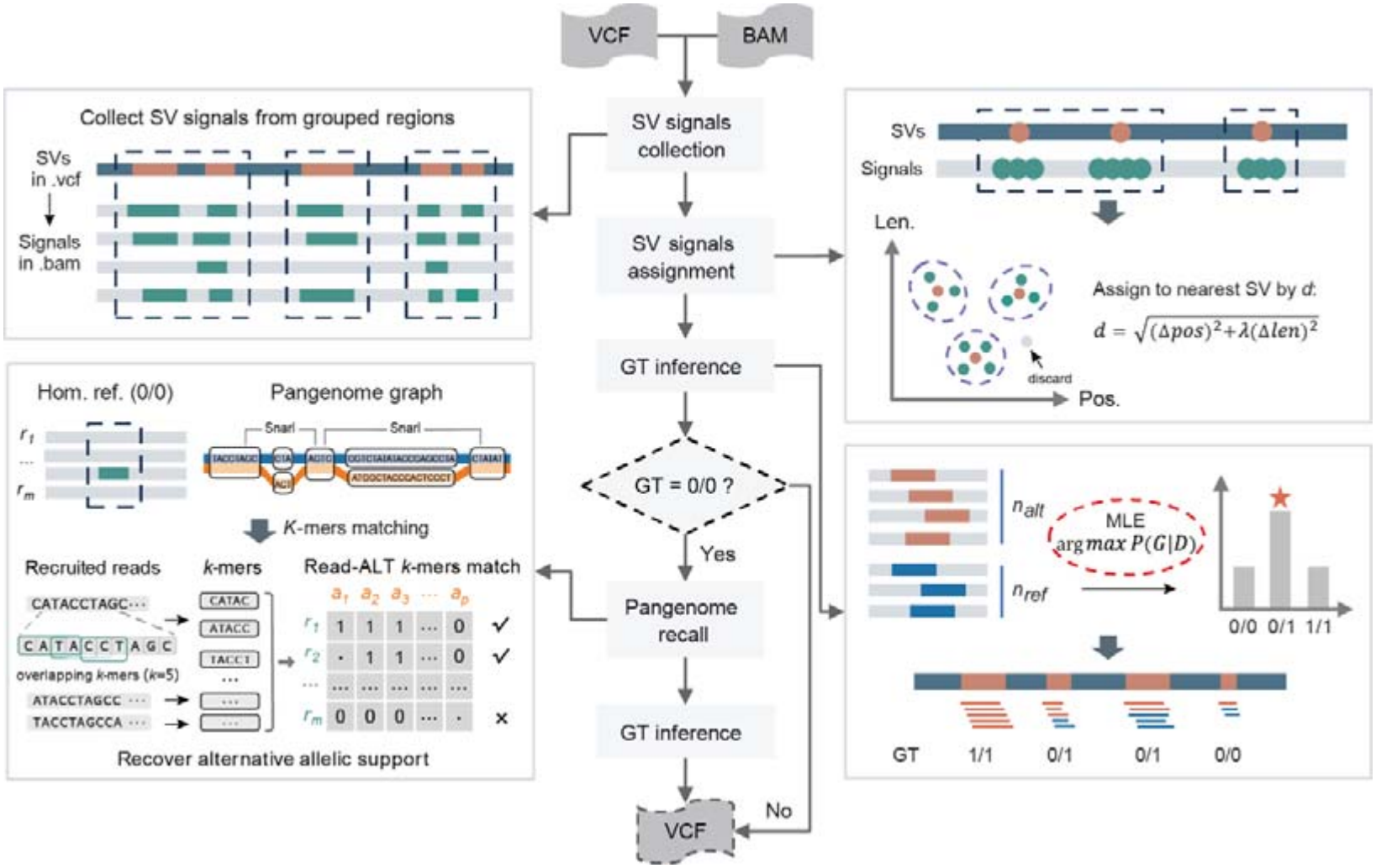
Overview of SVTP. SVTP groups nearby SVs into local regions, assigns alignment-derived signals to candidate variants using a composite distance that combines breakpoint displacement and SV-length difference. Initial diploid genotypes are inferred using a Maximum Likelihood Estimation (MLE) model. Sites called homozygous reference are reassessed when they overlap a pangenome bubble. K-mer concordance between recruited reads and compatible alternative haplotype paths is used to update alternative-allele support and recalculate genotypes.

SVTP integrates two complementary strategies for genotype inference: the accurate assignment of existing alignment-derived signals and the recovery of alternative-allele evidence insufficiently captured by linear-reference alignments. Regional signal assignment accounts for competition for shared evidence among neighboring variants while preserving the identity of each catalogue allele, thereby providing more specific allelic support for genotype inference. Pangenome-guided recall leverages alternative haplotype sequences to reassess initial homozygous-reference calls, recovering additional sequence-level evidence from recruited reads without whole-genome graph remapping. This combination improves the specificity and completeness of genotyping evidence, allowing more SVs to be reliably included in population-scale and locus-focused analyses.

### SVTP enables high performance SV genotyping of single sample

We first assessed SVTP using the newly released Genome in a Bottle (GIAB) Q100 benchmark for HG002, which provides more comprehensive truth set derived from a gapless, telomere-to-telomere genome assembly^17^. Using both PacBio HiFi and ONT reads, we compared SVTP with four long-read genotypers, Kanpig, SVJedi-graph, Sniffles (in “force-calling” mode)^18^ and cuteFC. At 48× coverage, SVTP achieved genotype concordance of 89.7% for HiFi and 88.3% for ONT, exceeding the next-best method by approximately 10% on both platforms (**Fig. 2a**; **Supplementary Table 1** and **Supplementary Fig. 1** for details). SVTP remained the most accurate method as coverage decreased, retaining concordances of 76.4% and 79.1% at 5× HiFi and ONT, respectively, compared with maximum of 57.6% and 54.4% for the other methods. The results indicate that SVTP’s advantage becomes more pronounced as sequencing coverage decreases, reflecting robust genotype inference under limited read support. Consistent with its higher genotype concordance, SVTP also produced the genotype distribution closest to that of the Q100 benchmark, with the fewest homozygous-reference (0/0) calls (**Supplementary Fig. 2**). Because Q100 comprises high-confidence non-reference SVs, these excess 0/0 calls indicate failures to recover alternative-allele evidence. These results show pangenome haplotypes supplying alternative-allele representations in regions poorly served by linear reference. As a direct ablation, disabling pangenome recall module reduced genotype concordance on both HiFi and ONT data, supporting the contribution of pangenome-guided evidence recall (**Supplementary Fig. 3**).

**Fig. 2.**
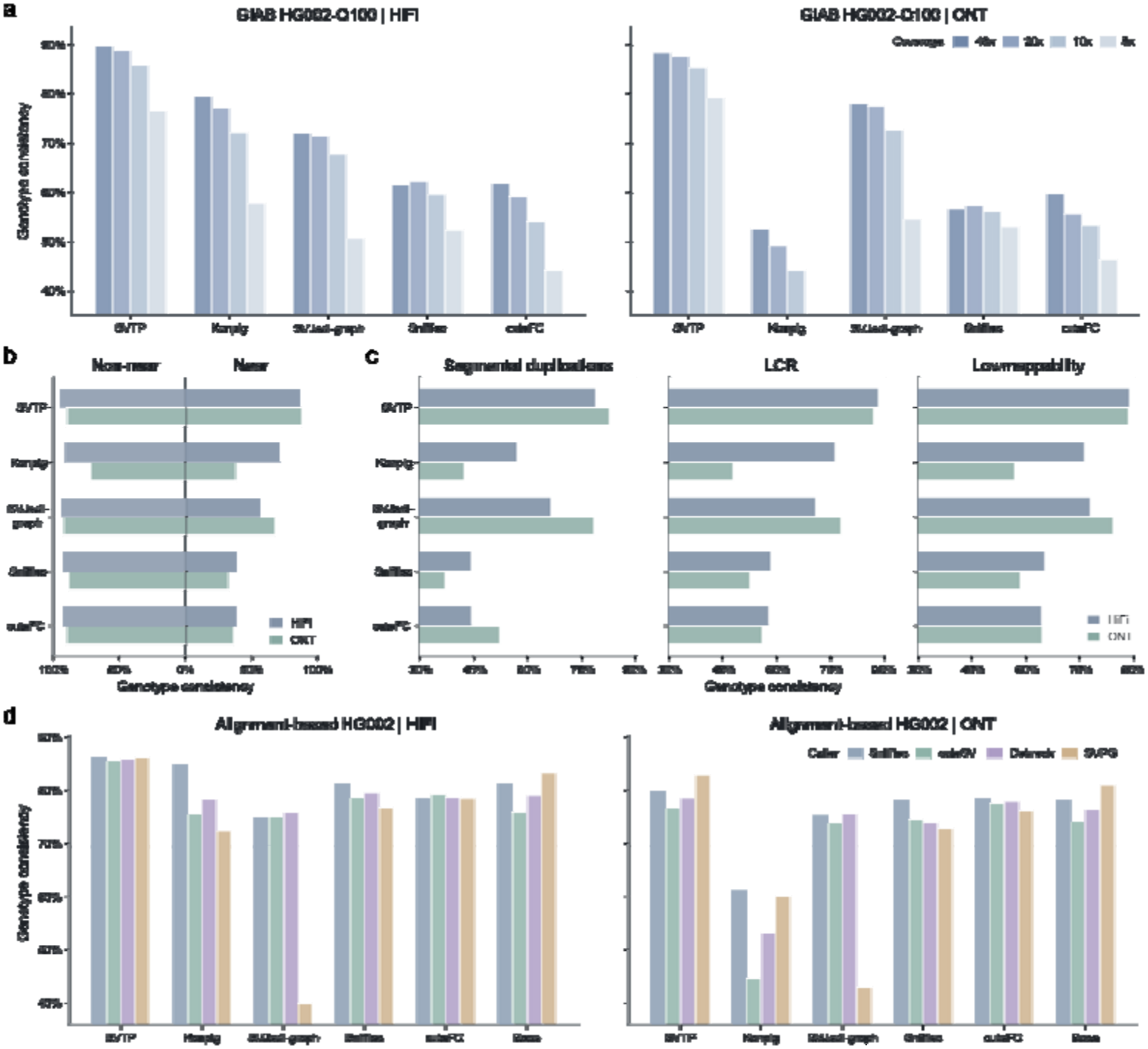
Single-sample SV genotyping performance in HG002. **a**, Genotype concordance against the GIAB HG002 Q100 benchmark using PacBio HiFi (left) and ONT (right) reads at 48×, 20×, 10× and 5× coverage. **b**, Genotype concordance for SVs with (Near, right) or without (Non-near, left) another catalogue SV within 1,000 bp. **c**, Genotype concordance in segmental duplications, low-complexity regions (LCRs) and low-mappability regions. **d**, Genotype concordance after re-genotyping callsets generated by Sniffles, cuteSV, DeBreak and SVPG using HiFi (left) and ONT (right). Base denotes the original caller genotypes.

Performance differences were greatest in genomic contexts where read evidence was difficult to align or assign, reflecting the increased complexity of these loci. We stratified Q100 loci by according to whether another SV occurred within 1,000 bp. **Supplementary Figure 4** shows the distribution of the number of neighboring variants. SVTP genotype concordance for HiFi and ONT, respectively, was 94.7% and 89.7% in non-neighboring regions and 85.7% and 87.2% in neighboring regions (**Fig. 2b; Supplementary Table 2** and **Supplementary Fig. 5** for details). In comparison, the performance of the other methods deteriorated more strongly in neighboring regions. Across segmental duplications, low-complexity regions (LCRs) and low-mappability regions, SVTP maintained concordance of 78.7–88.4% with HiFi and 82.7–88.4% with ONT, exceeding the next-best method by approximately 4.3–12.3% (**Fig. 2c**; **Supplementary Table 3** for details). For an independent assessment, we constructed a Dipcall-based benchmark^19^ from the HPRC haplotype-resolved assembly of NA19240. SVTP again achieved the highest genotype concordance across different stratified regions (**Supplementary Table 4** and **Supplementary Fig. 6**).

We next evaluated whether SVTP remained effective when candidate variants were obtained from conventional alignment-based SV discovery. We generated HG002 callsets independently using four commonly long-read SV callers including Sniffles, cuteSV, DeBreak^20^ and SVPG^21^, and re-genotyped each callset with the five genotyping methods. SVTP improved the original caller genotypes for every catalogue on both platforms (**Fig. 2d**; **Supplementary Table 5** for details). The gains ranged from 2.8–9.6% for HiFi and from 1.5–2.6% for ONT; other genotyers showed stronger dependence on the source of the candidate VCF and in several cases decreased concordance relative to the original calls. This indicates the improvement of SVTP extended from high-confidence assembly-derived SVs to the heterogeneous SV representations produced by different discovery tools, supporting the use of SVTP as a general genotyping framework for long-read SV callsets.

### Single-sample genotyping with multi-sample SV catalogues

Resources such as HGSVC^5^ and gnomAD-SV^3^ provide high-confidence multi-sample SV catalogues that allow genotyping of previously discovered variants in individual genomes, establishing allele presence and zygosity for downstream functional and clinical interpretation. We first applied SVTP using 35× HiFi reads from NA12878 to genotype the Platinum Pedigree (CEPH-1463) SV catalogue^22^, which comprises 35,662 SVs from seven individuals. Across all catalogue sites, SVTP achieved the highest genotype concordance at 87.1%, compared with 83.6% for the next-best method (**Fig. 3a** and **Supplementary Table 6**). To assess genotyping accuracy specifically at sites carrying alternative alleles, we excluded homozygous-reference sites, under which SVTP maintained the highest concordance at 86.7%, with only a marginal decrease from the overall result. As a complementary assessment of inheritance consistency, we genotyping a trio consisting of NA12877, NA12878, and NA12879 from CEPH-1463. Across 24,260 eligible loci, SVTP produced 318 Mendelian errors with no missing sites (**Fig. 3b** and **Supplementary Table 7**). Counting either an error or a missing genotype against the same eligible-site denominator gave a rate of 1.3% for SVTP, compared with 4.6–12.7% for the other methods, combining low Mendelian inconsistency with complete genotype.

**Fig. 3.**
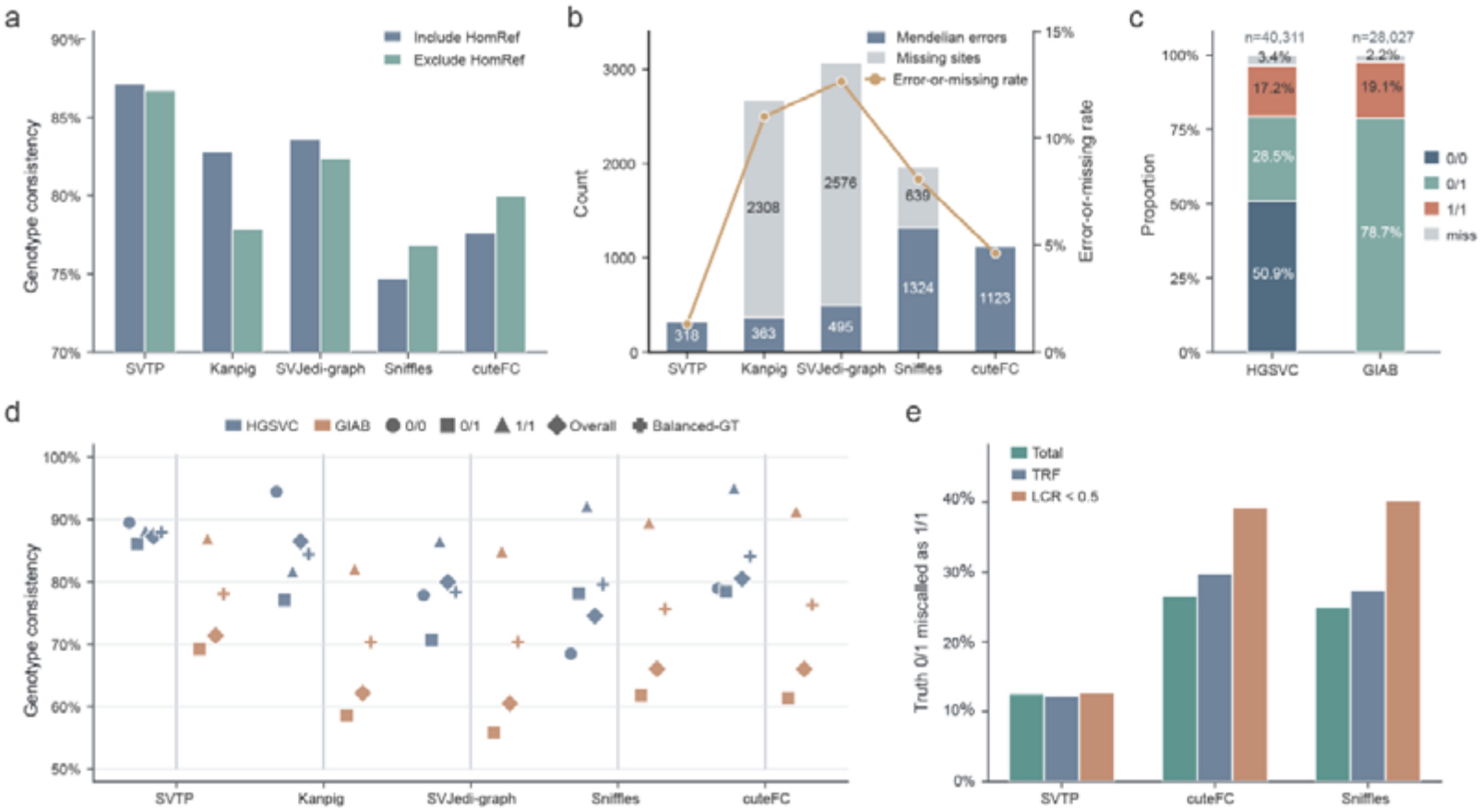
Genotyping performance using multi-sample SV catalogues. **a**, Genotype concordance for NA12878 using the CEPH-1463 catalogue. **b**, Mendelian errors and genotype missingness in a trio. **c**, Genotype composition of the HGSVC and GIAB Q100 benchmark sets for HG002. **d**, Concordance of HG002 genotypes inferred from HiFi reads using the HGSVC SV catalogue, evaluated against the HGSVC genotypes and GIAB Q100 benchmark. Balanced-GT is the unweighted mean of genotype-specific concordances. **e**, Percentage of matched GIAB Q100 heterozygous SVs (0/1) misclassified as homozygous alternative (1/1) across all loci (Total), tandem-repeat regions (TRF) and low-complexity regions (LCR annotation score <0.5).

We further genotyped HG002 from 48× HiFi reads using the larger 65-sample HGSVC SV catalogue. The evaluation of population-level SV genotypes can be affected by variant matching and representation differences introduced during cross-sample merging^14, 23^, with such effects becoming increasingly evident in larger cohorts. We therefore compared the inferred genotypes with both the HGSVC catalogue genotypes and the GIAB HG002-Q100 benchmark. **Figure 3c** show the two benchmark sets differed markedly in genotype composition: 50.9% of HGSVC loci were homozygous reference and 28.5% were heterozygous, whereas 78.7% of GIAB variants were heterozygous and no loci were homozygous reference **(Supplementary Table 8**). Against the HGSVC catalogue genotypes, SVTP achieved the highest overall concordance of 87.2% (**Fig. 3d** and **Supplementary Table 9**). When evaluated against GIAB, concordance decreased for all methods, but the reduction was particularly pronounced for Kanpig, consistent with its stronger performance on the abundant 0/0 class in HGSVC benchmark set. SVTP retained the highest concordance at 71.4%, exceeding the next-best method by 5.3%. These results suggest that SVTP maintains more balanced accuracy across reference and non-reference genotypes and is less sensitive to genotype composition in the population catalogue.

The genotype-specific results revealed substantial allelic biases in several competing methods. Although Sniffles and cuteFC showed high concordance for homozygous-alternative genotypes in the GIAB evaluation, they also more frequently misclassified true heterozygous SVs as 1/1 (**Fig. 3e**). The fraction of true 0/1 genotypes misclassified as 1/1 remained close to 10% for SVTP across the full set, tandem-repeat regions and low-complexity regions, whereas it increased markedly for Sniffles and cuteFC and approached 40% in low-complexity regions. This indicates that SVTP maintains more balanced allele-state discrimination and is consistent with its pangenome-guided recall recovering missed alternative-allele evidence without over-assigning support to the alternative allele.

### Multi-sample genotyping for population-scale studies

Population-scale studies require consistent genotyping of a common set of loci across individuals to support comparable allele-frequency (AF) estimates and downstream analyses. We next applied SVTP to a cohort of 100 individuals from the 1000 Genomes Project, using ONT data^7^ from 20 individuals in each of the five superpopulations (**Supplementary Table 10**). We re-genotyped the Sniffles-derived catalogue of 231,887 merged SVs using SVTP and Kanpig and compared the resulting genotype matrices with the original Sniffles genotypes. This took 8 h using SVTP compared with more than 14 h required by other methods, with a substantially runtimes advantage for larger cohorts (**Fig.4a**). Across 169,789 shared PASS insertion/deletion loci, SVTP force generated genotypes for all 16,978,900 sample–locus combinations (**Supplementary Fig.7** shows the size distribution of different SV types), compared with 15,665,631 (92.3%) for Sniffles and 16,640,734 (98.0%) for Kanpig (**Supplementary Fig. 8**). To define sets of common SVs suitable for downstream population analyses, we applied identical locus-level quality-control (QC) criteria to each matrix, requiring a cohort call rate of at least 95% and a minor allele frequency (MAF) of at least 0.10. This filtering retained 55,050 SV loci for SVTP, compared with 29,349 for Sniffles and 37,136 for Kanpig (**Supplementary Fig. 9** and **Supplementary Table 11**), with the corresponding genotype distributions shown in **Supplementary Fig. 10**. **Figure 4b** further shows SVTP yielded the largest number of uniquely genotyped SV loci among the three methods, per-sample median call rates further supported the improved genotype completeness of SVTP (**Supplementary Fig. 11**).

**Fig. 4.**
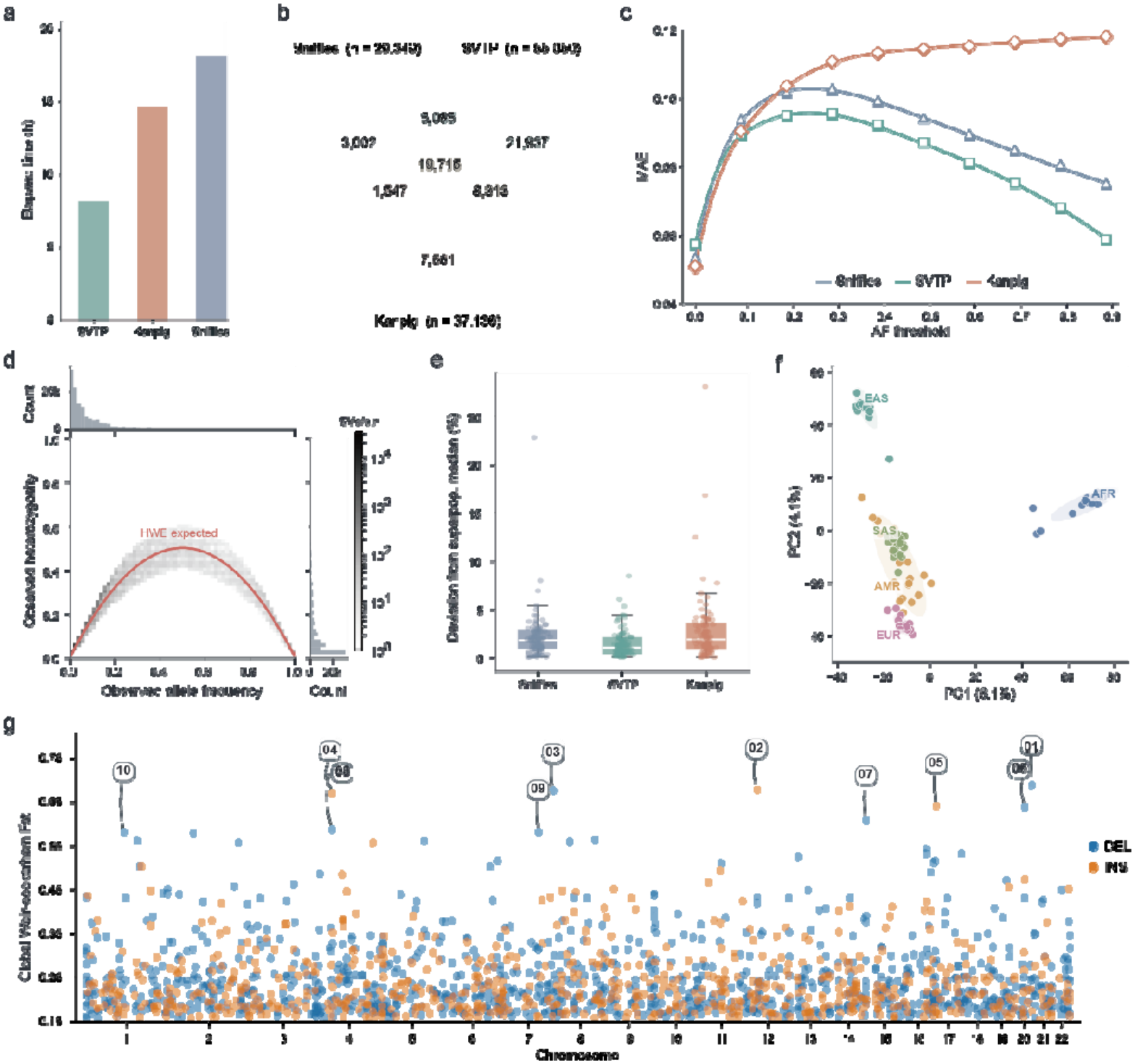
Genotyping large cohorts. **a**, Total runtime for cohort genotyping. **b**, Overlap among the SV loci retained by each method. **c**, Mean absolute error (MAE) of cohort allele-frequency (AF) estimates relative to an independent 65-sample HGSVC panel. At each threshold, MAE was calculated across loci with HGSVC alternative AF at or above the indicated value. **d**, Observed heterozygosity versus AF for SVTP-genotyped loci with MAF ≥0.01 and Hardy–Weinberg P ≥ 0.05. Shading indicates the number of SVs per bin. The red curve shows the expected heterozygosity. **e**, Absolute percentage deviation of each individual’s SV burden from the median for that individual’s superpopulation. SV burden is the sum of alternative-allele dosages. **f**, Principal component analysis of SVTP genotypes. Each point represents an individual, coloured by superpopulation (AFR, African, AMR, Admixed American, EAS, East Asian, EUR, European, and SAS, South Asian). PC1 and PC2 explain 6.1% and 4.1% of the variance, respectively. **g**, Global Weir–Cockerham fixation indices (Fst) across the five superpopulations, plotted by genomic position for SVs with Fst >0.15. Labels 01–10 identify the ten loci with the highest Fst.

Using the QC-filtered loci, we next assessed whether the increased genotype completeness translated into accurate population-level AF estimates. At shared loci, we compared AFs estimated from 100-sample cohort with those derived from high-quality assembly-derived HGSVC genotypes for 65 unrelated individuals representing the same five superpopulations. As low-frequency variants (AF<0.1) were progressively excluded, SVTP showed the lowest mean absolute error (MAE) over the common-variant range, with the error continuing to decrease at higher allele-frequency thresholds, showed excellent agreement with the HGSVC estimates (**Fig. 4c**). We further examined genotype-frequency consistency using Hardy–Weinberg equilibrium (HWE) and excess heterozygosity (ExcHet) scores. The proportion of sites failing either the HWE test (P < 10) or the missingness thresholds (>5%) was 3.8% for SVTP, compared with 32.1% for Sniffles and 5.2% for Kanpig. The analogous excess-heterozygosity/missingness filter showed the same ordering (**Supplementary Fig. 12; Supplementary Table 12** for details). **Figure 4d** shows the observed heterozygosity of SVTP-genotyped loci broadly followed the Hardy-Weinberg expectation across the AF spectrum (**Supplementary Fig. 13** shows other tools). Together, these results indicate that the additional genotypes recovered by SVTP preserve coherent AF and genotype-frequency patterns rather than simply increasing the number of non-missing calls.

We also examined whether the genotype matrices captured both consistency within superpopulations and genetic structure between them. To assess sample-level consistency relative to an ancestry-matched baseline, we quantified each sample’s deviation in alternate-allele burden from the median of its corresponding superpopulation. SVTP showed a lower median deviation of 1.0%, compared with 1.8% for Sniffles and 1.9% for Kanpig (**Fig. 4e; Supplementary Table 13** for details). We then used principal-component analysis (PCA) to assess ancestry-associated structure across superpopulations. The SVTP genotype matrix revealed clustering broadly consistent with superpopulation ancestry, with PC1 and PC2 explaining 6.1% and 4.1% of the variance, respectively (**Fig. 4f** and **Supplementary Fig. 14**).

Further analysis of the SVTP genotype matrix using Weir–Cockerham fixation indices (Fst)^24^ identified 2,314 candidate SVs exhibiting population differentiation (Fst > 0.15), of which 1,846 (79.8%) retained high differentiation in leave-one-sample-out analyses (**Fig. 4g; Supplementary Table 14** for details). The independent HGSVC resource supported this pattern. Across the 1,567 matched candidate SVs, median similarity between the centered population AF profiles was 0.915 (**Supplementary Fig. 15**). **Supplementary Figure 16** compares AFs across the five superpopulations in the SVTP 100-sample and HGSVC cohorts for the top 10 SV loci ranked by Fst. Two representative variants include a 511-bp insertion in *TRPV1*, which encodes a heat- and capsaicin-sensitive ion channel^25^, and a 76-bp deletion in the pigmentation-associated gene *ASIP*^26^, both enriched in AFR. We also identified a 315-bp insertion in *SLC30A9* that was nearly fixed in EAS but rare in AFR (AF = 1.000 and 0.025, respectively). *SLC30A9* encodes the zinc transporter ZnT9, and its predominant African and East Asian haplotypes have previously been associated with differences in cellular zinc homeostasis^27^, providing functional context for the differentiation observed at this locus.

### Targeted genotyping in complex gene regions

SVTP infers genotypes within local genotyping regions, making it well suited to targeted analysis of genes or loci of interest and enabling direct resolution of the carrier and allelic states of candidate SVs. We evaluated SVTP using GIAB Challenging Medically Relevant Genes (CMRG) benchmark for HG002, which covers 273 genes that are difficult to genotype owing to sequence homology, repetitive sequences, and complex variation^28^. Additionally, we included Locityper, a method specifically designed for targeted genotyping of complex polymorphic genes^29^. At 48× coverage, SVTP achieved highest genotype concordances of 98.1% for HiFi and 93.1% for ONT (**Fig. 5a; Supplementary Table 15** for details). This advantage increased as sequencing coverage decreased. For example, even at 5× coverage, SVTP maintained genotype concordance above 80%, outperforming the other methods by up to 40.7%. **Supplementary Figure 17** shows the distribution of true- and false-positive records in the targeted genotyping benchmark. **Supplementary Figure 18** shows an insertion at the *GPI* locus that only SVTP successfully genotyped. This gene encodes a glycolytic enzyme whose deficiency is associated with nonspherocytic hemolytic anemia^30^.

**Fig. 5.**
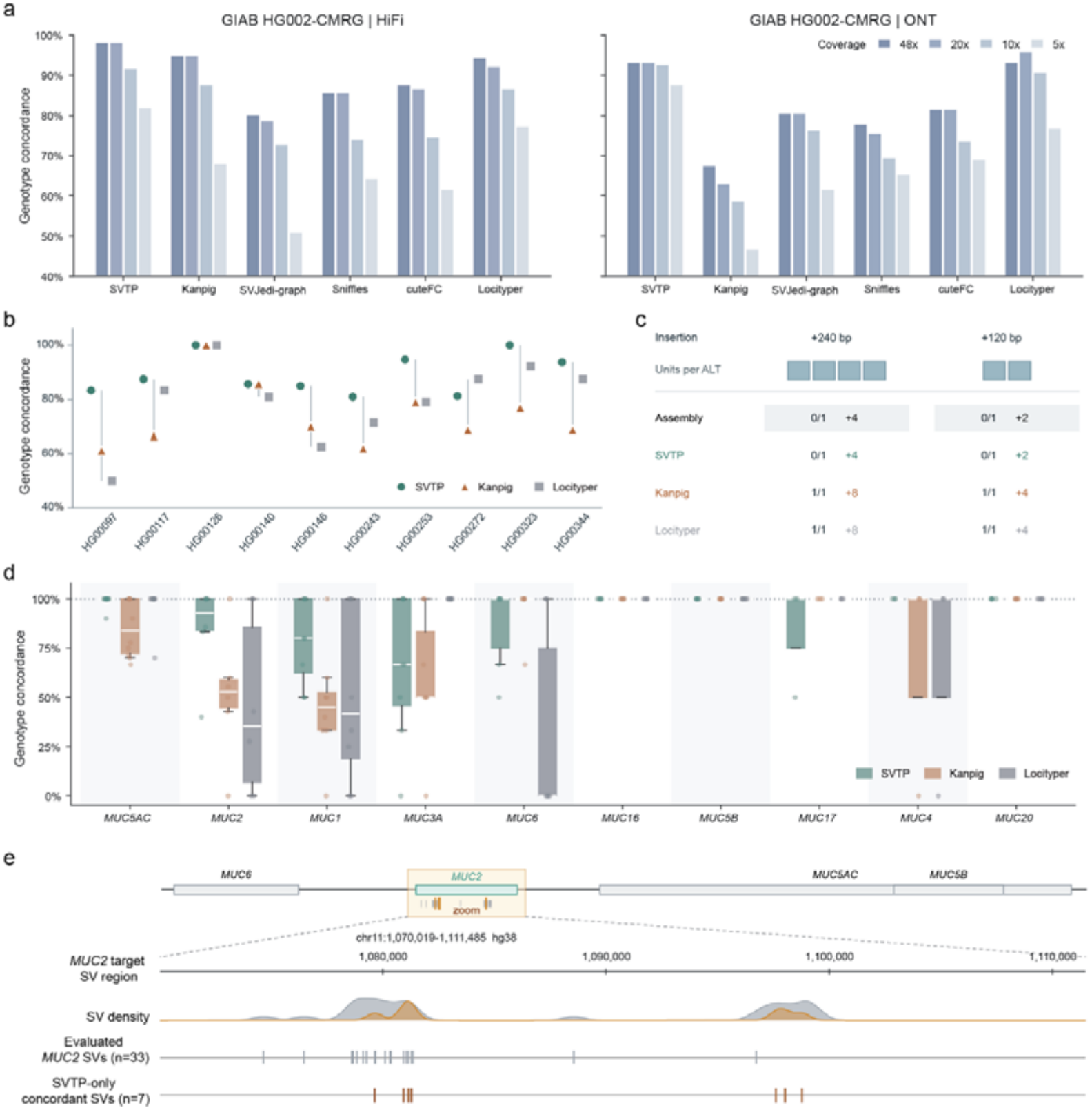
Targeted SV genotyping in complex gene regions. **a**, Genotype concordance against the GIAB HG002-CMRG benchmark using HiFi (left) and ONT (right) reads at 48×, 20×, 10× and 5× coverage. **b**, Concordance with assembly-derived genotypes for SVs in targeted *MUC* gene regions in ten HPRC individuals. **c**, Two *MUC1* insertions (240 and 120 bp) in HG00344. SVTP retains the assembly-supported heterozygous genotypes, corresponding to diploid gains of four and two 60-bp repeat units. Kanpig and Locityper infer homozygous alternate genotypes, doubling these increments. **d**, Per-gene genotype concordance distributions for *MUC* genes with at least five target SVs across at least three samples. **e**, Density profiles and genomic positions of 33 evaluated *MUC2* SV records (gray) and seven records with assembly-concordant genotypes only for SVTP among the three methods (orange). The upper schematic shows the surrounding gene cluster.

Mucin tandem repeats vary in both copy number and sequence composition^31, 32^. To evaluate targeted SV genotyping in the highly polymorphic *MUC* gene family (**Supplementary Table 16**), we compared SVTP, Kanpig and Locityper against assembly-derived genotypes from ten HPRC individuals (**Supplementary Table 17**). Of 196 sample–SV records, 193 had complete assembly-derived genotypes. SVTP achieved the highest genotype concordance, correctly genotyping 169 of 193 records (87.6%), compared with 138 (71.5%) for Kanpig and 146 (75.6%) for Locityper (**Fig. 5b**; **Supplementary Table 18**). Sequence annotation identified 36 sample–SV records for which the inserted or deleted sequence could be fully partitioned into coding repeat units, representing 25 distinct alleles in eight individuals. Among 27 heterozygous expansion records, SVTP recovered the exact repeat-copy increment for 21 (77.8%), compared with 18 (66.7%) for Kanpig and 15 (55.6%) for Locityper (**Supplementary Table 18**). For example, in HG00344, two heterozygous insertions of 240 and 120 bp in the coding Variable Number Tandem Repeat (VNTR) of the membrane-bound mucin gene *MUC1*^31^ added four and two 60-bp repeat units per alternative allele, respectively. SVTP correctly genotyped both insertions as heterozygous, whereas Kanpig and Locityper called both homozygous alternate, implying diploid gains of eight and four repeat units, respectively (**Fig. 5c**). By retaining the assembly-supported dosage of each insertion, SVTP avoided overestimating its contribution to diploid repeat content and quantified coding-repeat variation more accurately. **Supplementary Figure. 19** shows another example at *MUC2* in HG00146.

We next compared gene-level performance for *MUC* genes represented by at least five target SVs across at least three samples. SVTP performed well across most genes, and had the highest mean genotype concordance at 89.6%, compared with 80.3% for Kanpig and 79.3% for Locityper (**Fig. 5d; Supplementary Table 19**). At the *MUC2* locus, for example, seven of the 33 evaluated SV genotypes were correctly inferred only by SVTP (**Fig. 5e; Supplementary Table 20**). Functional annotation linked genes with SVTP-only concordant genotypes to processes including gastrointestinal epithelial maintenance, host–microbiota regulation^33^, phosphatidylcholine metabolism and cellular stress responses, with *MUC2* and *MUC4* contributing to the epithelial-maintenance annotations (**Supplementary Fig. 20**; **Supplementary Table 21**). Together, these results show that SVTP improves both genotype recovery and repeat-allele dosage inference in highly polymorphic mucin loci, providing a more reliable basis for locus-specific interpretation of repeat-associated SV.

## Discussion

Here we present SVTP, a method that uses the haplotype-resolved pangenome reference to genotype predefined SVs from long-reads. In single-sample benchmarks using sample-specific SV catalogues, SVTP consistently improved genotype accuracy across sequencing coverages and platforms. This advantage extended to genotyping individual genomes against multi-sample SV catalogues, where a broader range of candidate alleles complicates the assignment of read support. When applied to a 100-sample cohort, SVTP produced a more complete genotype matrix in less time, supporting efficient population-scale genotyping. This clearly illustrates the benefit of this approach that can easily scale to new population long-read challenges. In complex medically relevant genes, SVTP also resolved the allelic states of overlapping SVs through accurate, fast targeted genotyping (**Supplementary Table 22**) targeted genotyping of overlapping SVs to resolve their allelic states. These results establish pangenome-guided evidence integration as a practical strategy for extending SV genotyping from individual to population-scale analysis and locus-specific resolving.

A central challenge in SV genotyping is assigning sequencing evidence to the correct candidate variant. Closely spaced or overlapping SVs can have similar breakpoint and length signatures, making independent evaluation prone to redundant or incorrect assignment of supporting evidence^12, 13^. SVTP groups nearby variants into local genotyping regions and assigns alignment-derived signals to the most compatible candidates using breakpoint and length similarity, preserving individual catalogue entries while accounting for their shared local genomic context. A further challenge is that alignments to a single linear reference can incompletely represent structurally divergent alleles. An initial homozygous-reference call may therefore reflect insufficient alternative-allele support rather than true allele absence. SVTP reassesses these calls by comparing read-derived k-mers with alternative haplotype sequences in the pangenome, thereby recovering alternative-allele evidence that may have been missed or weakened during linear-reference alignment. This design combines pangenome sequence diversity with the computational efficiency of existing linear-reference alignment workflows.

Merging SV calls across samples can amplify the above problems by bringing more nearby candidates into the same catalogue and including alleles absent from the genome being genotyped^14, 23^. Under these conditions, systematic genotyping errors can accumulate across samples, biasing allele-frequency estimates and altering which loci are retained for downstream analyses. SVTP showed consistent benefits in both individual genotyping against population SV catalogues and cohort genotype matrix generation, providing a more reliable basis for association studies and population-genetic inference. Similar difficulties arise in targeted genotyping of complex medically relevant genes, where tandem repeats and structurally diverse alleles complicate the interpretation of read support^28, 29^. Nearby candidate variants can compete for the same alignment signals, while differences in repeat number and sequence composition can leave alternative haplotypes incompletely represented by linear-reference alignments. The advantages SVTP showed in the CMRG and *MUC* benchmarks support its use for targeted allele-state inference in these complex gene regions.

Several limitations remain. SVTP depends on the accuracy, representation and sequence resolution of the variants in its predefined SV catalogue. The diversity of the available pangenome and the specificity of informative k-mers also limit pangenome-guided recall, particularly in highly repetitive or homologous regions. Furthermore, the present evaluation focuses primarily on human long-read datasets and a limited number of cohorts. Establishing the generalizability of SVTP will require evaluation in larger and more diverse cohorts, in additional populations and with emerging sequencing technologies. Improvements in SV catalogue harmonization, complex-allele representation and population-specific pangenomes may extend the range of loci for which targeted reassessment is informative.

Overall, SVTP provides a genotyping framework in which potentially ambiguous homozygous-reference calls are subjected to further allele-aware evaluation using pangenome resources, rather than accepted solely on the basis of absent alternative-allele support. As pangenome resources become increasingly diverse and comprehensive, this strategy offers a promising route towards more reliable SV genotyping.

## Methods

### SVTP methodology

#### Construction of local target regions

SVTP uses a region-based strategy to extract sequencing features, jointly representing spatially proximal SVs within a shared local genomic context. Given an input VCF file, candidate SVs were first sorted by genomic coordinate and sequentially partitioned into non-overlapping target regions. Starting from the leftmost variant, each region was iteratively extended to include consecutive SVs whose breakpoints were separated by <=1,000 bp (default threshold), on the basis that closely spaced variants may share, overlap or compete for the same local sequencing evidence. Region extension was terminated when the distance to the next SV exceeded this threshold, at which point a new target region was initiated. The genomic span of each resulting region was defined by the outermost breakpoints of its constituent SVs. This region-based representation enables joint evaluation of sequencing evidence at complex loci while reducing redundant alignment scanning and repeated attribution of the same local evidence to neighboring candidate SVs.

### Extraction and assignment of SV evidence

For each target region, SVTP retrieves overlapping alignments from the input BAM file and extracts SV-associated signals from CIGAR operations and split-alignment patterns, including evidence for insertions, deletions and more complex local rearrangements. When a region contains multiple candidate SVs, SVTP formulated signal assignment as a nearest-neighbour matching problem. For each signal and candidate SV, a weighted distance was denoted as: 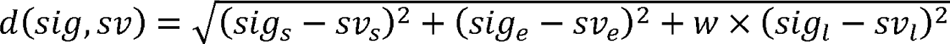, where *sig_s_* and *sig_e_* denote the start and end coordinates of the SV signal, *sv_s_* and *sv_e_* denote the corresponding candidate SV breakpoints, and *sig_l_* and *sv_l_* denote the respective event lengths. The length term receives a higher weight *w* (default, 5) to penalize signals with incompatible event sizes while retaining breakpoint proximity as a spatial constraint. Each signal is compared with all candidate SVs in the region and assigned to the candidate with the minimum distance if it satisfies the predefined matching criterion. Signals that do not meet this criterion are discarded as unreliable evidence and excluded from genotype inference.

When a target region contains a single candidate SV, SVTP assigns all compatible signals in the region directly to that candidate. For candidate sets expected to contain a higher proportion of false-positive or heterogeneous signals, SVTP also evaluates signal consistency before genotype inference. It calculates pairwise distances between signals using the same distance metric, constructs a distance matrix and uses hierarchical clustering to group the signals into at most two clusters. A single coherent cluster is treated as consistent evidence for one underlying SV event and proceeds to genotype inference. If the signals form two distinct clusters and their relative sizes meet the predefined threshold (default, 0.3), SVTP treats the evidence as heterogeneous. It assigns a heterozygous genotype (0/1) without further likelihood-based refinement to avoid overconfident calls from mutually inconsistent signals.

After signal assignment and consistency filtering, SVTP counts the reads carrying compatible signals assigned to each candidate SV as alternative-allele support. Reference-supporting reads span the corresponding variant interval and have no assigned alternative signal. SVTP uses the alternative- and reference-support counts to calculate genotype likelihoods.

### Genotype likelihood model

SVTP infers diploid genotypes for each candidate SV from the numbers of reference- and alternative-supporting reads observed within a 1,000-bp window flanking the variant. The three possible genotypes are homozygous reference (0/0), heterozygous (0/1) and homozygous alternative (1/1). Let *R* and *A* denote the numbers of reference- and alternative-supporting reads, respectively. The model assumes that read observations are conditionally independent given the genotype and uses a platform-specific error probability *e*. For homozygous genotypes, it assigns probability *e* to discordant reads and (1 – *e*) to concordant reads. For the heterozygous genotype, reference- and alternative-supporting reads each have probability 0.5. The genotype likelihoods are therefore proportional to (1 – e)^R^*e*^A^, 0.5^R+A^ and (1 – e)^A^*e*^R^ for genotypes 0/0, 0/1 and 1/1, respectively. SVTP assigns equal prior probabilities to the three genotypes and reports the genotype with the highest posterior score. When an allele frequency *f* is supplied, SVTP can instead calculate the genotype priors under Hardy–Weinberg equilibrium, with probabilities *prior* (0/0) = (1 – *f*)^2^, *prior* (0/1) = 2*f*(1 – *f*) and *prior* (1/1) = *f*^2^. We used fixed error probabilities of 0.01 and 0.10 for PacBio HiFi and ONT data, respectively.

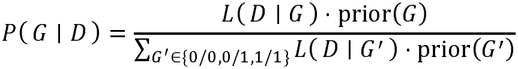

SVTP reports the genotype with the highest posterior probability and expresses its confidence as a Phred-scaled genotype quality (GQ) score, calculated as –10log_10_(1 – *P*(*G*_best_ | *D*)).

### Pangenome-guided genotype recall

SVTP applies a pangenome-guided recall step to candidate SVs initially genotyped as homozygous reference. For each candidate, SVTP first determines whether its reference coordinates overlap a bubble in the pangenome graph. Candidates without an overlapping bubble retain their initial genotype. For candidates overlapping a bubble, the alternative graph sequences represented by the corresponding paths are examined, and the sequence whose length is closest to that of the catalogue SV is selected as the candidate alternative allele.

SVTP then evaluates read support for the selected graph allele using k-mer matching. By default, 31-mers are generated from the candidate alternative sequence. Reads overlapping the SV interval and its 1,000-bp flanking regions are retrieved from the input BAM file and converted into corresponding k-mer sets. The support score for the candidate allele is calculated as 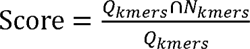, where *Q_kmers_* denotes the set of k-mers derived from the candidate alternative sequence and *N_kmers_* denotes the k-mers observed in the recruited reads. Candidate alleles with Score > 0.90 are considered supported by the sequencing data, and the corresponding observations are added to the alternative-allele support used for genotype inference. The genotype likelihood model is subsequently reevaluated using the updated allele-support counts to obtain the final genotype. The corrected genotypes are written to the sample genotype field of the original VCF while preserving the remaining VCF structure and variant records.

### Multi-sample genotyping mode

SVTP implements a multi-sample workflow that accepts a shared SV catalogue, a coordinate-matched pangenome graph and multiple BAM files, each representing one sample. Catalogue parsing, construction of local genotyping regions and pangenome indexing are performed once for the cohort. The resulting variant definitions, region boundaries and pangenome index are reused across samples, reducing repeated preprocessing while ensuring that all samples are evaluated against the same set of candidate SVs.

Within this shared framework, read processing and genotype inference are performed independently for each sample, after which the inferred genotypes are consolidated into an SV-by-sample matrix, with rows representing variants in the input catalogue and columns representing individual samples. Each entry contains the final genotype inferred for a specific sample–SV pair, such as 0/0, 0/1 or 1/1. This organization directly produces a consistently indexed cohort genotype matrix, avoiding separate per-sample execution and subsequent merging of genotype outputs.

### Benchmarking methodology

#### Benchmarking genotypers on HG002 and NA19240

We evaluated single-sample genotyping using the GIAB HG002 Q100 benchmark set (GRCh37_HG2-T2TQ100-V1.1). SVTP (v1.0.0), Kanpig (v1.0.1), SVJedi-graph (v.2.1), Sniffles (v2.3.3) and cuteFC (v1.0.0) genotyping from HiFi and ONT alignments at 48×, 20×, 10× and 5× coverage. Genotyping concordance was quantified by the genotype concordance reported by Truvari (v5.2) for matched SVs. Evaluations were restricted to insertions and deletions within the GIAB Q100 high-confidence regions using the “--includebed” parameter. Detailed software versions and command-line parameters are provided in Supplementary Note.

Nearby-SV strata were defined using Truvari (anno numneigh options), indicating the presence of another catalogue SV within 1 kb. Performance in difficult genomic contexts was evaluated by intersecting benchmark records with segmental duplications, low-complexity regions and low-mappability annotations from the GIAB-released genome stratifications^34^.

To assess robustness to candidate-catalogue construction, HG002 SV callsets generated independently by Sniffles (v2.3.3), cuteSV (v2.1.1), DeBreak (v1.2) and SVPG (v1.4.1) were genotyped using the same sequencing reads. Each callset was normalized and restricted to PASS insertions and deletions ≥50 bp before genotyping. Genotype performance was evaluated against the GIAB Q100 benchmark within the corresponding high-confidence regions using Truvari.

Generalization to an independent genome was evaluated using NA19240 HiFi and ONT data. A sample-specific benchmark SV set was generated with Dipcall from the corresponding haplotype-resolved HPRC assembly and restricted to PASS SVs ≥50 bp. Genotype concordance was evaluated with Truvari within the high-confidence regions defined by Dipcall.

### Single-sample genotyping with merged multi-sample catalogues

Single-sample genotyping against population-derived SV catalogues was evaluated using the CEPH-1463 pedigree and HGSVC datasets. Truvari was used to assess genotype concordance between the genotypes extracted from the corresponding test-sample column of the merged VCF and those generated by each method. In addition to overall genotype concordance, balanced genotype concordance (Balance_GT) was calculated as the unweighted arithmetic mean of genotype concordance across the three genotype classes (hom_ref, het and hom_alt), thereby assigning equal weight to each class. For the HGSVC evaluation, analyses were restricted to variants with a catalogue allele frequency ≥0.10, with HG002 genotypes additionally benchmarked against the GIAB Q100 truth set within GIAB high-confidence regions.

As part of the CEPH-1463 evaluation, a trio analysis was performed using HiFi data from the father, mother and offspring, with each individual genotyped independently against the same merged SV catalogue. Mendelian consistency and genotype missingness were evaluated using a custom script. For each eligible SV, the parental genotypes were used to enumerate all Mendelian-compatible offspring genotypes, and the observed offspring genotype was classified as a Mendelian error when it was incompatible with all possible parental allele combinations. Sites were considered callable only when genotypes were available for all three trio members. The Mendelian error rate was calculated as the number of Mendelian-inconsistent sites divided by the number of callable sites. Missingness was evaluated separately as the proportion of eligible sites lacking a genotype in at least one trio member, and a stricter error-or-missing rate was calculated as the sum of Mendelian errors and sites with at least one missing genotype divided by the total number of eligible sites.

Genotype-specific results for the HGSVC evaluation were obtained from the genotype matrices generated by Truvari. Misclassification of truth-set heterozygous variants as homozygous alternative was quantified among all matched truth heterozygous records. The analysis was further stratified by tandem-repeat regions and low-complexity regions defined by the GIAB Q100 annotations, with low-complexity regions restricted to annotation scores <0.5.

### Cohort genotyping benchmark

Population-scale genotyping used ONT alignments from 100 individuals randomly selected from the 1000 Genomes Project cohort, comprising 20 individuals from each of the African, Admixed American, East Asian, European and South Asian superpopulations. A shared SV catalogue was generated using the Sniffles2 combine mode. The original Sniffles genotypes were compared with re-genotypes on the shared catalogue from SVTP and Kanpig. SVTP directly generated a cohort-level genotype matrix using its multi-sample mode, whereas Kanpig followed the project-level VCF workflow described in its GitHub repository.

Allele-frequency concordance was evaluated against an independent 65-sample HGSVC panel with no overlapping sample identifiers with the 100-sample 1000 Genomes cohort. For each callset, we retained autosomal biallelic SVs ≥50 bp with FILTER values of PASS or “.” and valid genotype fields, and recalculated allele frequency from genotype-derived allele counts as AC/AN. Partially missing genotypes contributed observed alleles to AN, whereas genotype call rate was defined as the proportion of samples with complete diploid genotypes. Candidate loci were matched between the 1000 Genomes and HGSVC panels by chromosome, SV type, breakpoint proximity and event length, requiring a start-coordinate difference ≤100 bp and a length similarity ≥0.90; deletions additionally required an end-coordinate difference ≤100 bp and an overlap fraction ≥0.50 relative to the longer event. Only reciprocal one-to-one matches shared across all three tool callsets and with genotype call rates ≥0.90 in HGSVC and each cohort callset were retained. For each tool, allele-frequency error was defined as the absolute difference between the 1000 Genomes estimate and the corresponding HGSVC estimate and summarized by MAE. Threshold analyses used cumulative subsets defined by HGSVC allele-frequency cutoffs; all statistics were calculated from the unsmoothed estimates.

Site-level Hardy–Weinberg and excess-heterozygosity P values and missingness were read from the VCF INFO fields generated by BCFtools (v1.20)^35^ the allele-frequency–heterozygosity visualization, ites were retained if minor-allele frequency was at least 0.01 and the Hardy–Weinberg P value was at least 0.05. Observed heterozygosity was the fraction of called individuals with genotype 0/1; the Hardy–Weinberg expectation was 2*f*(1 – *f*).

Per-sample SV burden was the sum of alternative-allele dosage across this joint set. The relative deviation from the sample’s superpopulation median was the absolute difference between the individual burden and the median, divided by that median and multiplied by 100. For principal-component analysis, missing dosages at each site were replaced by the site mean, variants were centered and scaled to unit variance, and singular-value decomposition was applied.

We estimated Weir–Cockerham Fst jointly across the five superpopulations at each site as 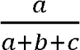, where *a* is the variance component among superpopulations, *b* is the component among individuals within superpopulations, and *c* is the component within individuals. For loci with full-cohort Fst >0.15, we recalculated Fst after excluding each individual in turn. We retained an SV if its Fst was defined and remained above 0.15 in all 100 iterations.

For each retained and matched SV *s*, we paired the alternate AF estimates from SVTP and HGSVC for the same five superpopulations. We quantified the similarity of these profiles using Pearson’s correlation coefficient *r_s_*, giving each superpopulation equal weight:

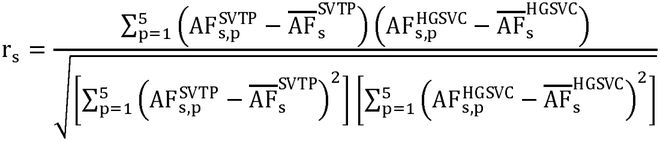

Here, *AF_s,p_* is the alternate allele frequency of SV in superpopulation (*p*), and 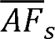 is the arithmetic mean of the five superpopulation AF estimates within the indicated cohort. This correlation is equivalent to the cosine similarity of the two mean-centered AF profiles. We took the median of *r_s_* across matched SVs to summarize the typical similarity of their cross-population AF profiles.

For both metrics, we estimated 95% confidence intervals using 1,000 genomic block bootstrap replicates. We assigned SVs to nonoverlapping 1 Mb blocks within each chromosome using their coordinates. In each replicate, we drew the same number of occupied blocks with replacement, retained all SVs in each sampled block, and recalculated both summaries. The 2.5th and 97.5th percentiles of the bootstrap distributions defined the confidence limits.

### Targeted genotyping benchmark

The performance of each genotyper in the CMRG regions was evaluated using Truvari against the GIAB-released benchmark set (HG002_GRCh38_CMRG_SV_v1.00). Candidate targeted genotyping SVs were extracted from the ten HPRC samples’ Dipcall callsets and restricted to predefined *MUC* gene regions within the Dipcall high-confidence regions. Only PASS SVs ≥50 bp were retained for genotyping. Each sample was independently genotyped from its corresponding HiFi alignments using SVTP, Kanpig and Locityper (v1.6.1).

Dipcall callsets generated from haplotype-resolved assemblies produced with hifiasm (v0.19.9)^36^. Evaluation was performed using custom scripts implementing SV matching criteria similar to Truvari. Candidate SVs were matched to Dipcall records on the basis of breakpoint proximity and event size similarity. A match required the same chromosome, a start-coordinate difference ≤500 bp and a size ratio, defined as the length of the shorter event divided by that of the longer event, >0.70. When multiple Dipcall records satisfied these criteria, the record with the smallest start-coordinate difference, followed by the smallest event-length difference, was selected. Genotypes were normalized by removing phase information and ordering the two alleles before comparison. A variant was considered comparable only when a matching Dipcall record and a non-missing genotype from the evaluated method were both available. Genotype concordance was calculated as the proportion of comparable variants for which the inferred genotype matched the Dipcall genotype. Missing Dipcall matches, missing tool records and missing genotypes were recorded separately and excluded from the concordance denominator.

Functional enrichment analysis was performed for genes containing SVTP-specific concordant genotypes, defined as sample–variant events for which the SVTP genotype was concordant with the Dipcall reference genotype whereas both Kanpig and Locityper were discordant. Genes represented by these events were subjected to Gene Ontology Biological Process^37^ and KEGG pathway^38^ enrichment analysis using Enrichr^39^. Significant terms were ranked according to their FDR-adjusted P values, and enrichment strength was represented as –*log*_10_ (*FDR*). For visualization, significant terms were grouped into broad functional categories, including host-defense and epithelial functions, metabolism, cellular stress-related processes and KEGG pathways, and representative terms with the lowest adjusted P values were displayed.

## Data availability

Sequencing and alignment data are as follows: GIAB HG002 HiFi data are publicly available via the National Center for Biotechnology Information (NCBI) at https://ftp-trace.ncbi.nlm.nih.gov/giab/ftp/data/AshkenazimTrio/HG002_NA24385_son/PacBio_HiFi-Revio_20231031/; HG002 ONT available via NCBI at https://ftp-trace.ncbi.nlm.nih.gov/giab/ftp/data/AshkenazimTrio/HG002_NA24385_son/UCSC_Ultralong_OxfordNanopore_Promethion/. NA12877, NA12878, and NA12879 HiFi data via Platinum Pedigree Consortium at <u>s3://platinum-pedigree-data/data/</u>, 100 samples ONT data via 1KG at https://ftp.1000genomes.ebi.ac.uk/vol1/ftp/data_collections/1KG_ONT_VIENNA/hg38/. NA19240 and 10 targeted genotyping samples via HPRC at https://s3-us-west-2.amazonaws.com/human-pangenomics/index.html?prefix=working/.

Benchmark sets are available as follows: HG002 genome wide available via NCBI at https://ftp-trace.ncbi.nlm.nih.gov/ReferenceSamples/giab/data/AshkenazimTrio/analysis/NIST_HG002_DraftBenchmark_defrabbV0.019-20241113/. Genome stratifications available via NCBI at https://ftp-trace.ncbi.nlm.nih.gov/ReferenceSamples/giab/release/genome-stratifications/v3.6/GRCh38@all/. Platinum Pedigree merged SV available via Platinum Pedigree Consortium at s3://platinum-pedigree-data/variants/. Human Genome Structural Variation Consortium 3 available via 1000 Genomes at https://ftp.1000genomes.ebi.ac.uk/vol1/ftp/data_collections/HGSVC3/release/Variant_Calls/1.0/GRCh38/. HG002 medical regions available via NCBI at https://ftp-trace.ncbi.nlm.nih.gov/ReferenceSamples/giab/release/AshkenazimTrio/HG002_NA24385_son/CMRG_v1.00/.

Reference genome are available as follows: GRCh38 available via 1000 Genomes at http://ftp.1000genomes.ebi.ac.uk/vol1/ftp/technical/reference/GRCh38_reference_genome/; Pangenome of GRCh38-464.gfa version available via Zenodo at https://zenodo.org/records/16728828.

## Code availability

Source code for SVPG is available at available at https://github.com/coopsor/SVTP.

## Acknowledgements

G.W. is supported by the National Natural Science Foundation of China (grant nos. 62225109 and 62650001). H.F is supported by the National Natural Science Foundation of China (grant no. 32471860). T.J. is supported by the National Natural Science Foundation of China (grant nos. 62622309, 32650419 and 62472120), the National Key Research and Development Program of China (2024YFC3406303), the Fundamental Research Funds for the Central Universities (XNJKKGYDJ2026010) and the open project of State Key Laboratory of Genome and Multi-omics Technologies (SKLGMT20260007).

## Author contributions

G.W., H.F. and T.J. conceived and supervised the study. H.H. designed, implemented SVTP and conducted the analyses. Z.J. contributed to experimental evaluation. H.H. and T.J. drafted the manuscript. All authors reviewed, revised and approved the final version of the manuscript.

