## Supplementary File for "Pangenome-guided population and targeted-level structural variant genotyping from long reads with SVTP"

Supplementary Contents

Supplementary Fig. 1. SV genotype concordance by variant type and size in HG002	1

Supplementary Fig. 2. Genotype category distributions in the HG002 benchmark	3

Supplementary Fig. 3. Effect of pangenome recall on SVTP genotype concordance	4

Supplementary Fig. 4. Distribution of neighboring SVs in the HG002 Q100 benchmark	5

Supplementary Fig. 5. Genotype concordance by local SV density in HG002	6

Supplementary Fig. 6. SV genotype concordance in difficult regions of NA19240	7

Supplementary Fig. 7. Size distribution of cohort insertions and deletions	8

Supplementary Fig. 8. Genotype completeness at shared cohort SV loci	9

Supplementary Fig. 9. SV locus counts before and after cohort quality control	10

Supplementary Fig. 10. Genotype distributions at cohort loci passing quality control	11

Supplementary Fig. 11. Per-sample genotype call rates for Sniffles and Kanpig	12

Supplementary Fig. 12. Cohort loci flagged by genotype frequency and missingness filters	13

Supplementary Fig. 13. Observed heterozygosity and Hardy–Weinberg expectations	14

Supplementary Fig. 14. Population structure inferred from Sniffles and Kanpig genotypes	15

Supplementary Fig. 15. Cross-cohort correlation of SV allele frequency profiles	16

Supplementary Fig. 16. Allele frequency profiles of the ten most differentiated SVs	17

Supplementary Fig. 17. Genotype agreement matrices for the HG002 CMRG benchmark	18

Supplementary Fig. 18. Read and pangenome graph evidence for a GPI insertion	19

Supplementary Fig. 19. MUC2 coding repeat insertions in HG00146	20

Supplementary Fig. 20. Functional annotations of mucin SVs resolved only by SVTP	21

Supplementary Note. Commands used	22

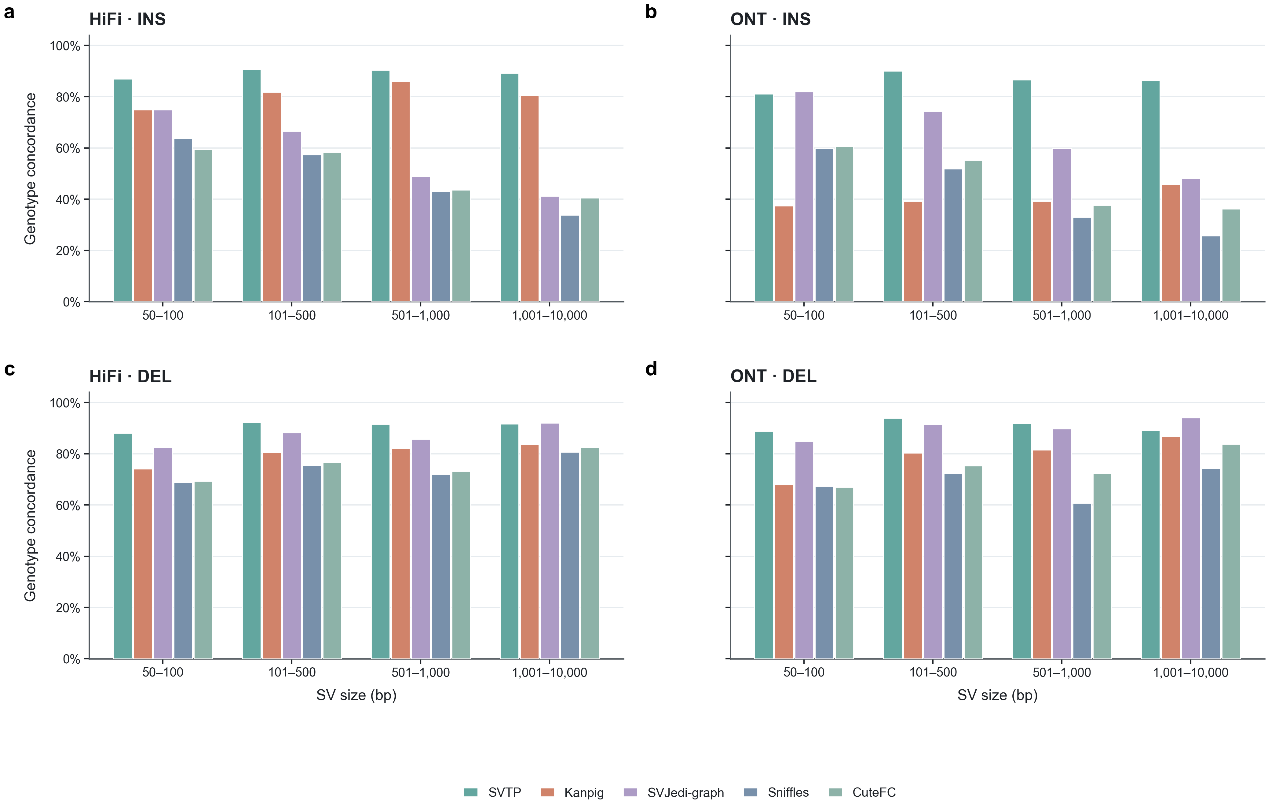

**Supplementary Fig. 1. SV genotype concordance by variant type and size in HG002.** Five genotypers (SVTP, Kanpig, SVJedi-graph, Sniffles and cuteFC) were evaluated against the GIAB Q100 benchmark using Truvari. Panels a and b show insertions and panels c and d show deletions, with PacBio HiFi in a and c and Oxford Nanopore Technologies (ONT) in b and d. Bars show genotype concordance in four SV size bins spanning 50–10,000 bp.

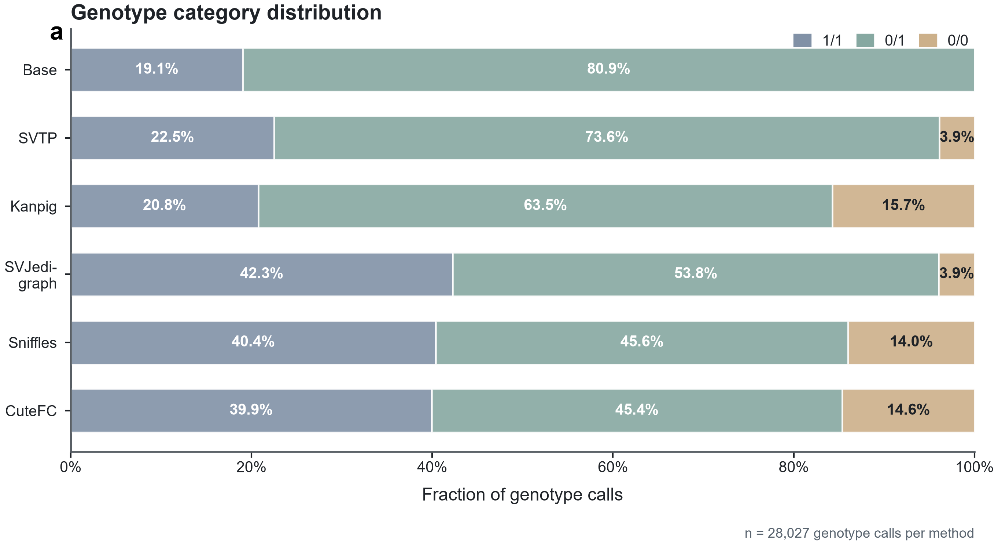

**Supplementary Fig. 2. Genotype category distributions in the HG002 benchmark.** Stacked bars compare the fractions of homozygous alternate (1/1), heterozygous (0/1) and homozygous reference (0/0) genotypes for the five tools and the GIAB Q100 truth set (Base). Each bar represents 28,027 genotypes.

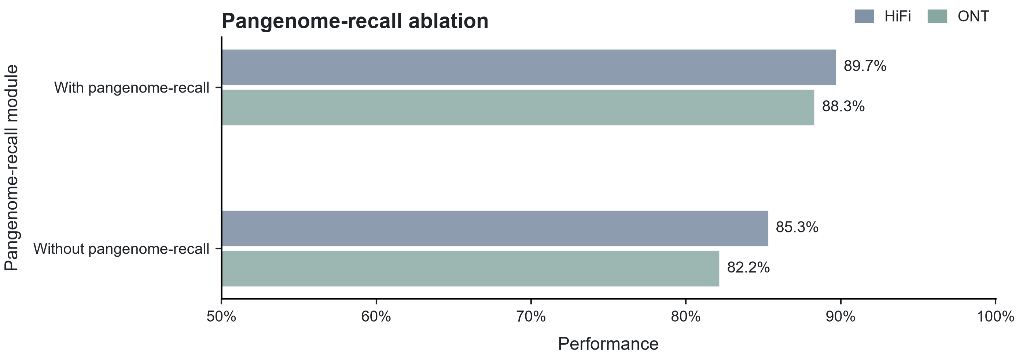

**Supplementary Fig. 3. Effect of pangenome recall on SVTP genotype concordance.** SVTP was evaluated with and without its pangenome recall module against the HG002 GIAB Q100 benchmark. Genotype concordance was 89.7% with the module and 85.3% without it on HiFi reads, and 88.3% with the module and 82.2% without it on ONT reads.

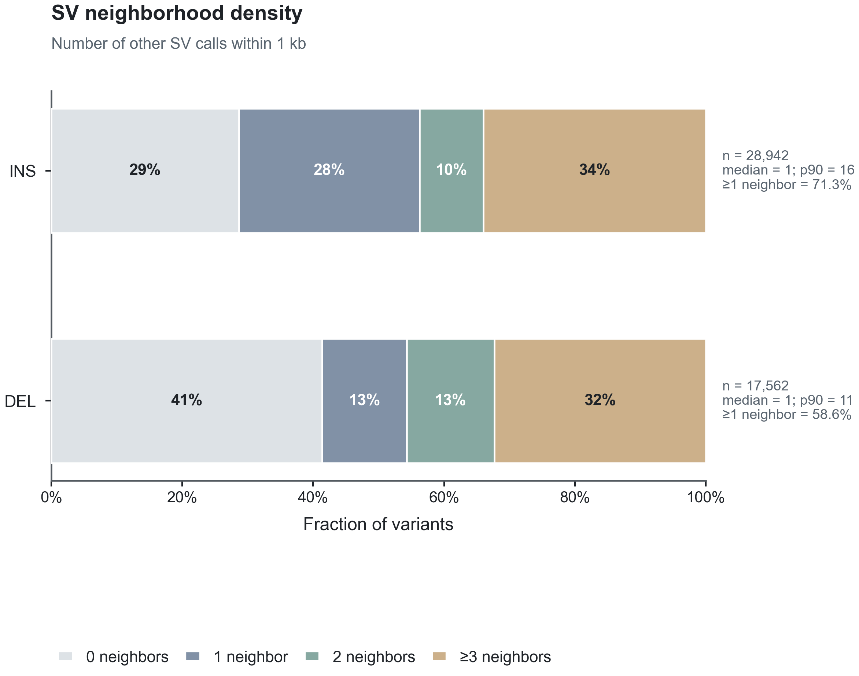

**Supplementary Fig. 4. Distribution of neighboring SVs in the HG002 Q100 benchmark.** Stacked bars show the fractions of benchmark insertions and deletions with zero, one, two or at least three other SVs within 1 kb. Annotations report the number of SVs, the median and 90th percentile of the neighbor count, and the fraction with at least one neighbor.

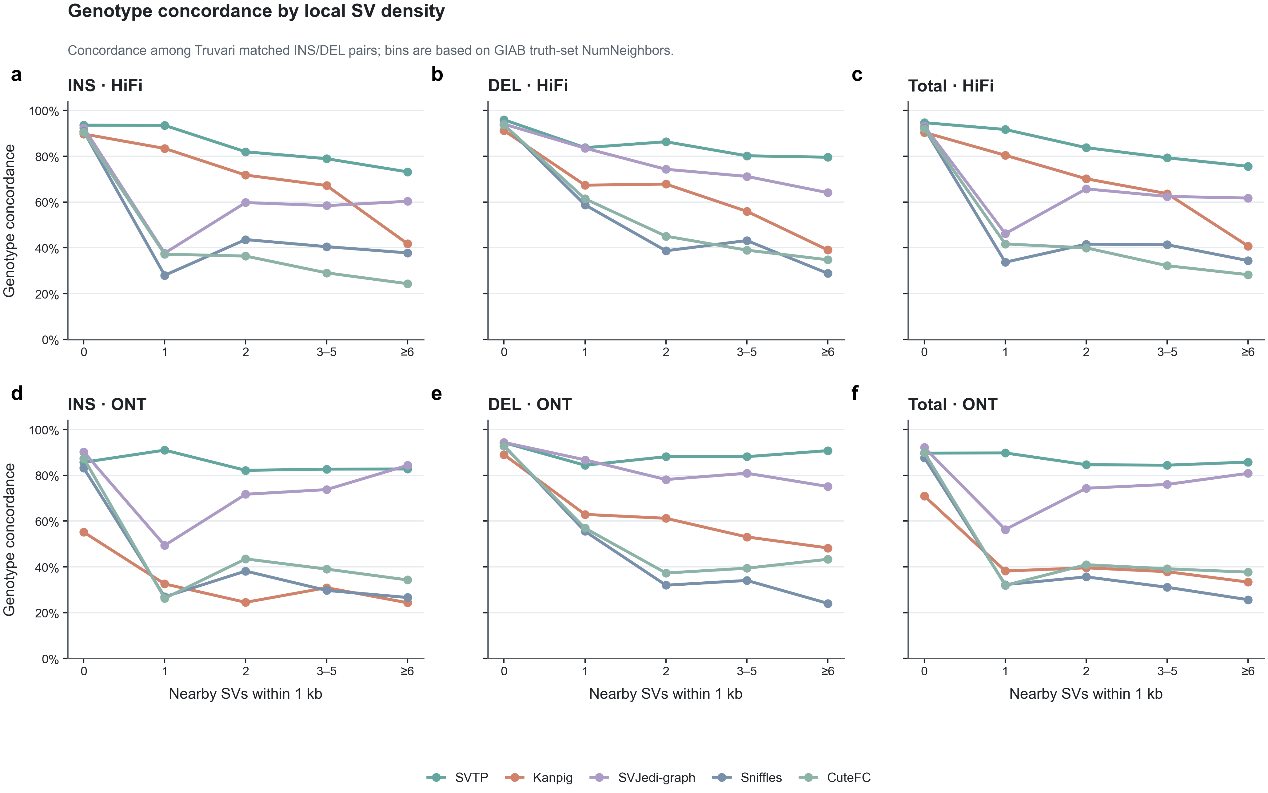

**Supplementary Fig. 5. Genotype concordance by local SV density in HG002.** Curves show genotype concordance among Truvari matched SVs for each genotyper. Panels a–c show HiFi results and panels d–f show ONT results for insertions, deletions and the two types combined (Total). The x axis groups benchmark SVs by the number of other SVs within 1 kb (0, 1, 2, 3–5 or at least 6).

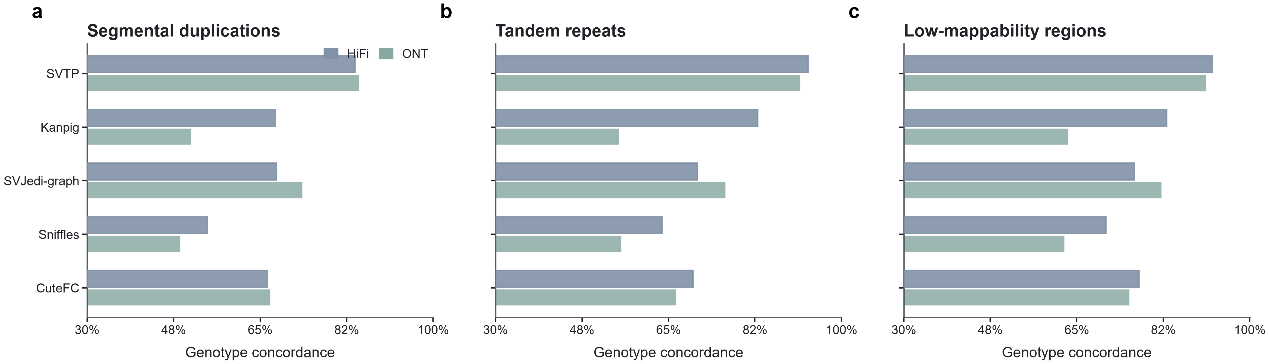

**Supplementary Fig. 6. SV genotype concordance in difficult regions of NA19240.** Truvari genotype concordance against the Dipcall benchmark derived from the NA19240 haplotype assemblies is shown for HiFi and ONT reads. Panels a–c show segmental duplications, tandem repeats and regions of low mappability, respectively.

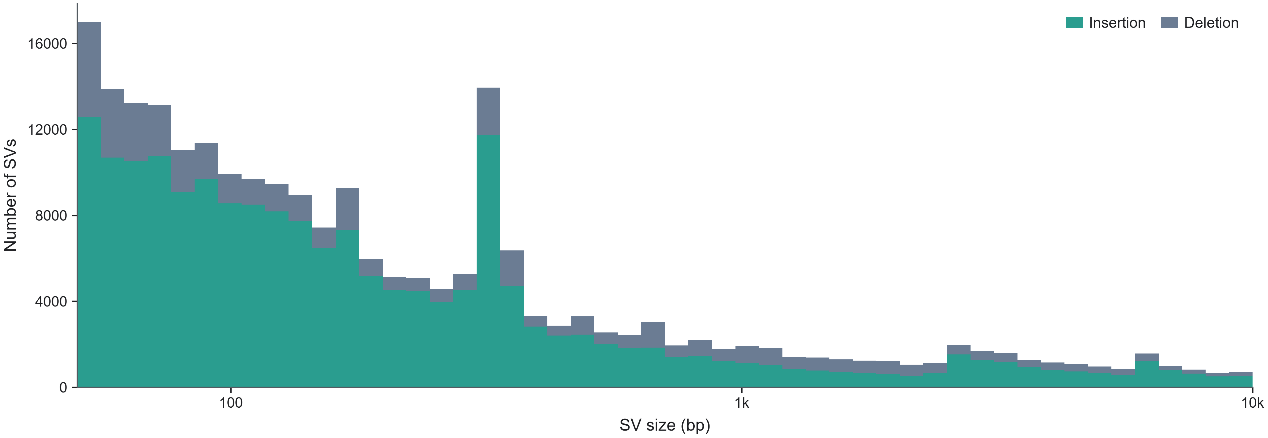

**Supplementary Fig. 7. Size distribution of cohort insertions and deletions.** Stacked histograms show counts of insertions and deletions among the shared PASS loci in the 100-sample 1000 Genomes Project ONT cohort. SV size is shown in base pairs on a logarithmic axis.

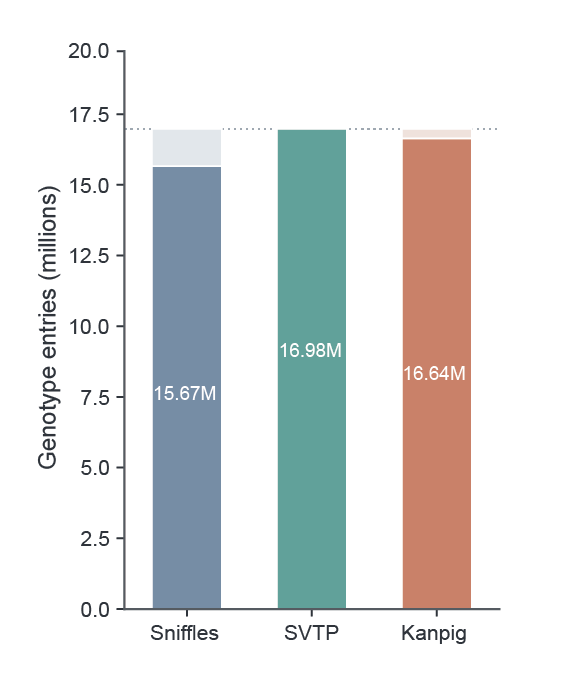

**Supplementary Fig. 8. Genotype completeness at shared cohort SV loci.** Across 169,789 shared PASS insertion and deletion loci in 100 samples, there were 16,978,900 possible sample–locus genotypes. Dark bar segments show called genotypes and pale segments show missing genotypes. Sniffles, SVTP and Kanpig returned 15.67 million, 16.98 million and 16.64 million genotypes, respectively.

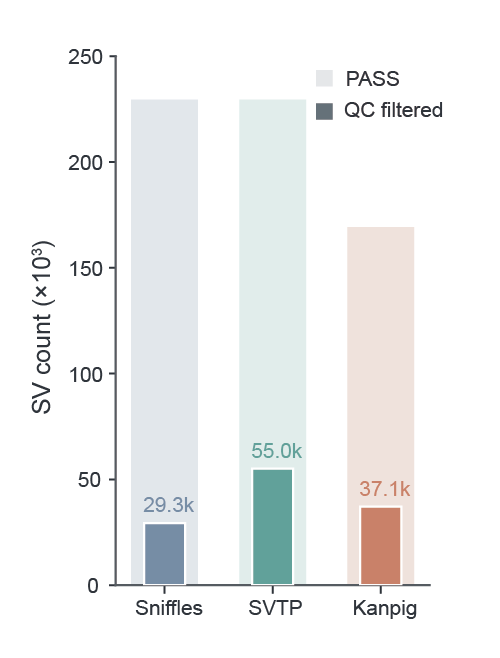

**Supplementary Fig. 9. SV locus counts before and after cohort quality control.** Light bars show the number of PASS loci and darker bars show the subset retained after applying the same criteria independently to each genotype matrix. Retained loci had a cohort call rate of at least 95% and a minor allele frequency of at least 0.10. Sniffles, SVTP and Kanpig retained 29,349, 55,050 and 37,136 loci, respectively.

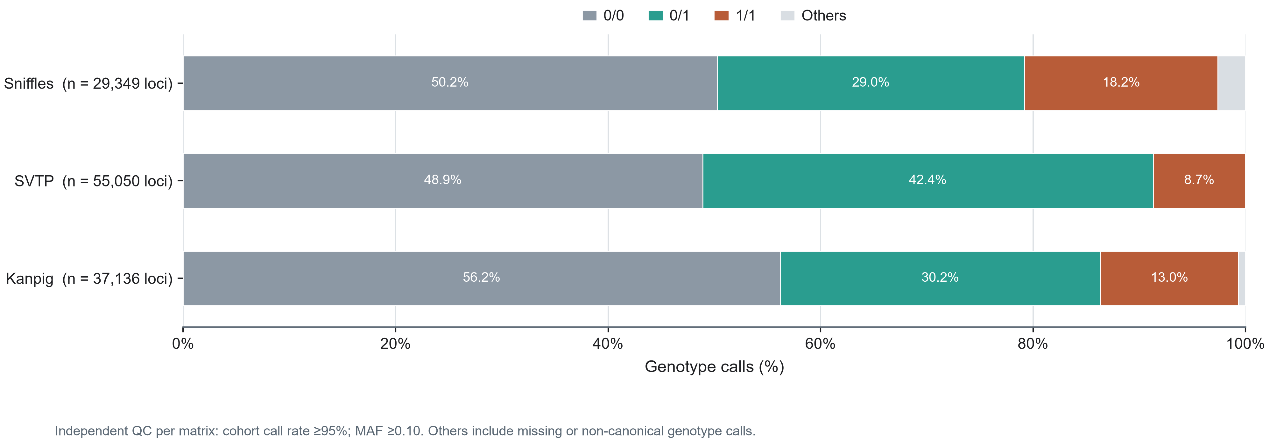

**Supplementary Fig. 10. Genotype distributions at cohort loci passing quality control.** Stacked bars show genotype fractions across the sample–locus entries retained by each tool after independent filtering for a call rate of at least 95% and a minor allele frequency of at least 0.10. The categories are homozygous reference (0/0), heterozygous (0/1), homozygous alternate (1/1) and other (missing or noncanonical) calls.

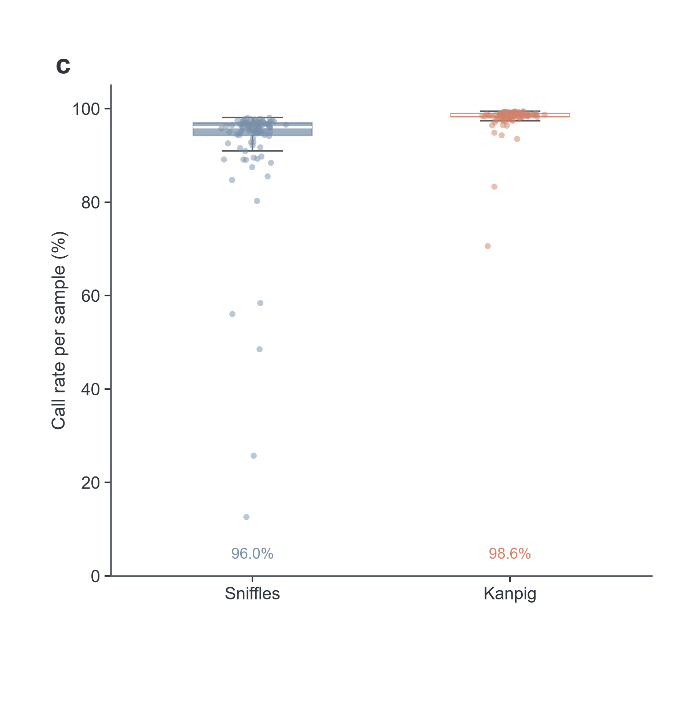

**Supplementary Fig. 11. Per-sample genotype call rates for Sniffles and Kanpig.** Each dot represents the percentage of loci with a genotype call for one individual in the 100-sample cohort. Box plots summarize the sample distributions, with median call rates of 96.0% for Sniffles and 98.6% for Kanpig. SVTP’s genotype call rate is 100%.

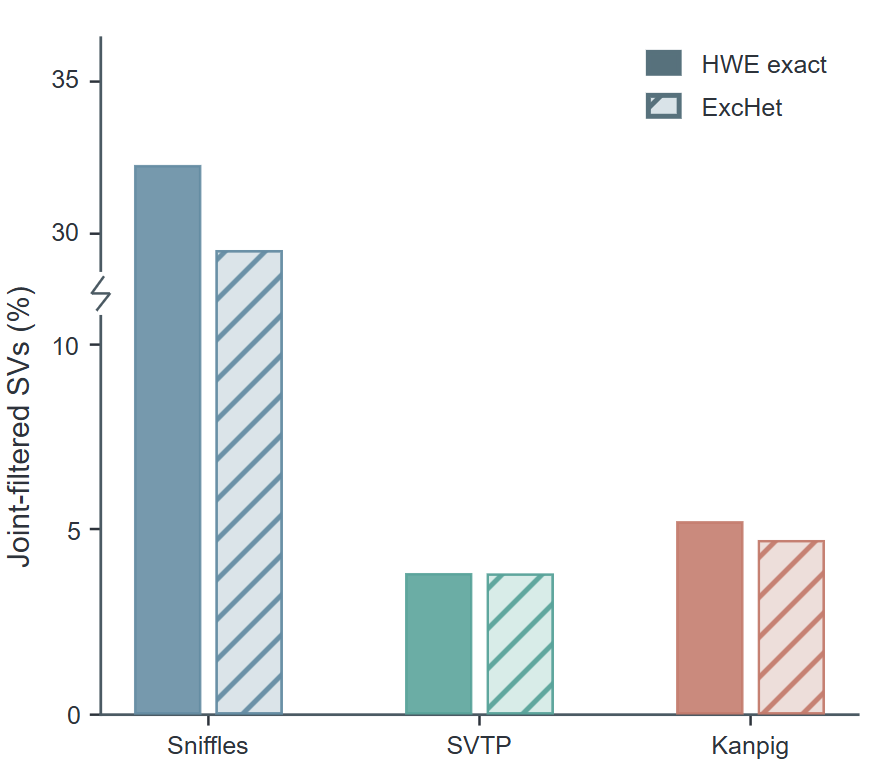

**Supplementary Fig. 12. Cohort loci flagged by genotype frequency and missingness filters.** Bars show the percentage of shared autosomal PASS insertion and deletion loci flagged for each tool. For each test, a locus was flagged if its P value was below 10⁻⁶ or its missing genotype rate exceeded 5%. Solid bars show results for the Hardy–Weinberg equilibrium (HWE) exact test and hatched bars show results for the excess heterozygosity (ExcHet) test.

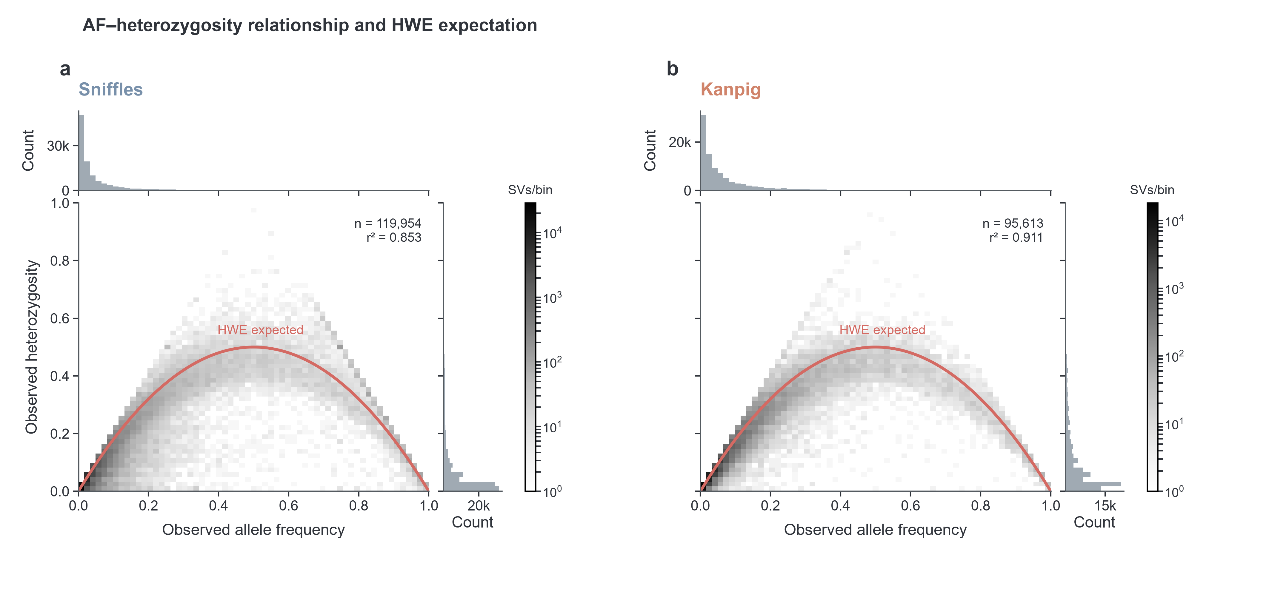

**Supplementary Fig. 13. Observed heterozygosity and Hardy–Weinberg expectations.** The density plots show observed heterozygosity against alternate allele frequency (AF) for Sniffles (a) and Kanpig (b). The red curve shows the Hardy–Weinberg expectation 2p(1 − p), where p is the observed AF. Darker bins contain more SVs, and the marginal histograms show the distributions of AF and heterozygosity. The reported r² is the squared Pearson correlation between observed and expected heterozygosity.

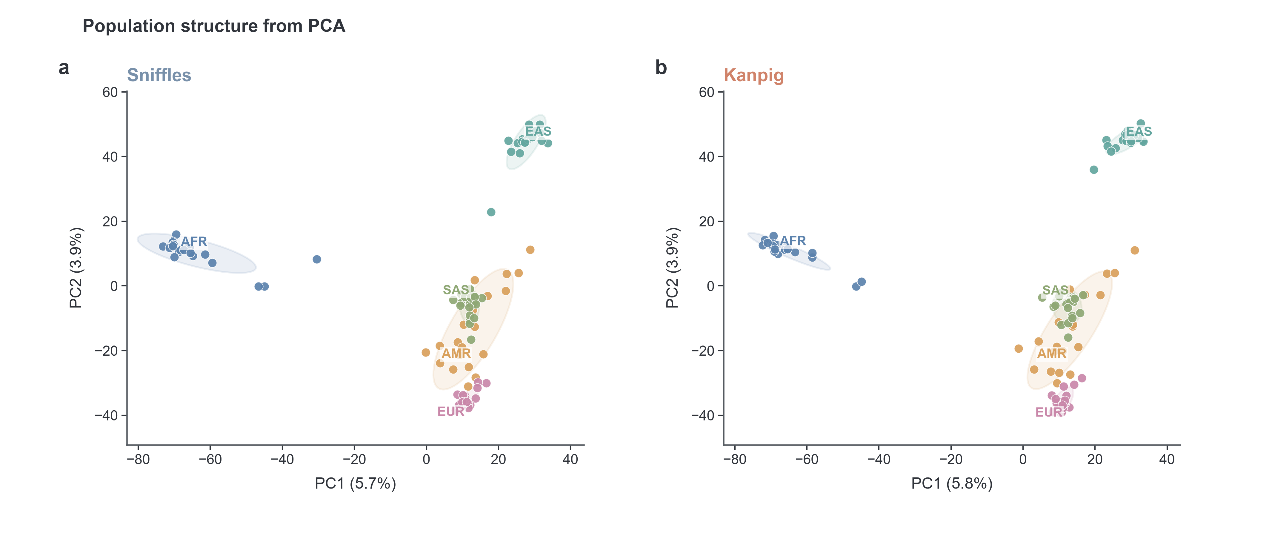

**Supplementary Fig. 14. Population structure inferred from Sniffles and Kanpig genotypes.** Principal component analysis of the 1000 Genomes Project cohort is shown for Sniffles (a) and Kanpig (b). Each point is one individual. Colors denote African (AFR), Admixed American (AMR), East Asian (EAS), European (EUR) and South Asian (SAS) superpopulations. Shaded ellipses summarize the within-group spread. Axis labels report variance explained by PC1 and PC2.

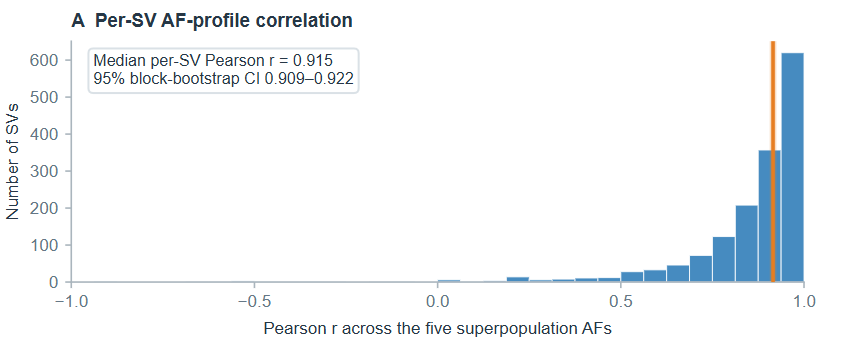

**Supplementary Fig. 15. Cross-cohort correlation of SV allele frequency profiles.** The histogram shows Pearson correlations between SVTP and Human Genome Structural Variation Consortium (HGSVC) allele frequency profiles across the five superpopulations for 1,567 matched candidate SVs. The orange line marks the median correlation (r = 0.915). The 95% confidence interval was 0.909–0.922 using a genomic block bootstrap.

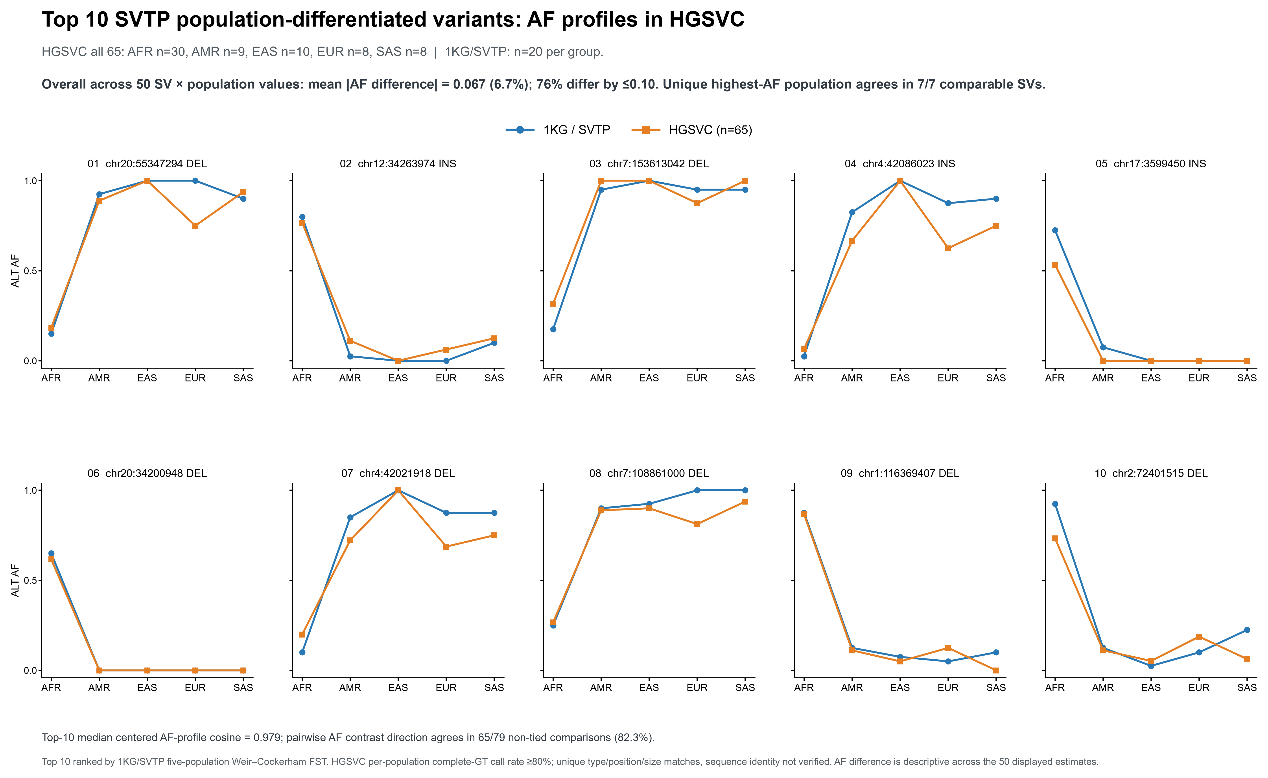

**Supplementary Fig. 16. Allele frequency profiles of the ten most differentiated SVs.** Each panel compares alternate allele frequencies from the SVTP 1000 Genomes Project cohort (100 individuals) and the HGSVC cohort (65 individuals) for one of the ten SVs ranked highest by the five-population Weir–Cockerham fixation index. The panels show the SV coordinate and type, with frequency estimates displayed for AFR, AMR, EAS, EUR and SAS.

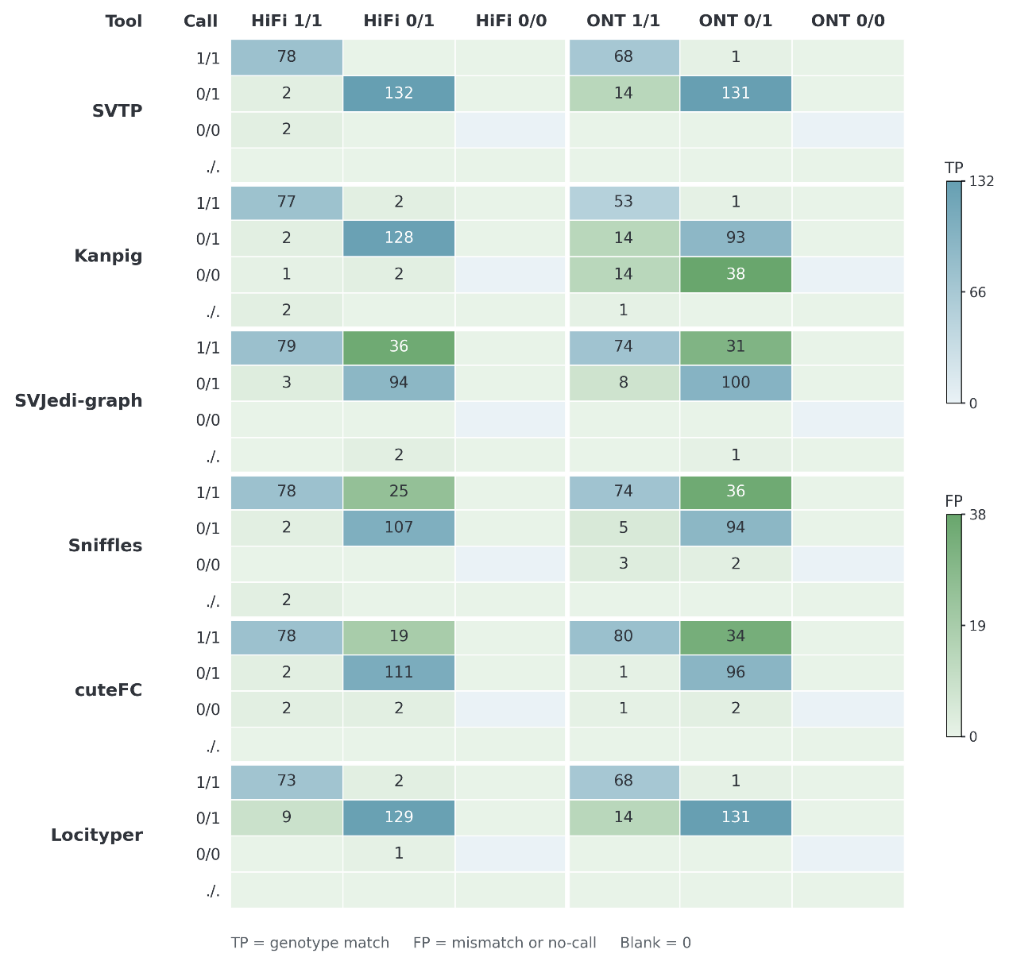

**Supplementary Fig. 17. Genotype agreement matrices for the HG002 CMRG benchmark.** Columns show benchmark genotypes for HiFi and ONT, and rows show the 1/1, 0/1, 0/0 and missing (./.) calls made by each of the six tools at the challenging medically relevant genes (CMRG) loci. Blue cells indicate matching genotypes, green cells indicate mismatches or missing calls, and blank cells represent zero observations.

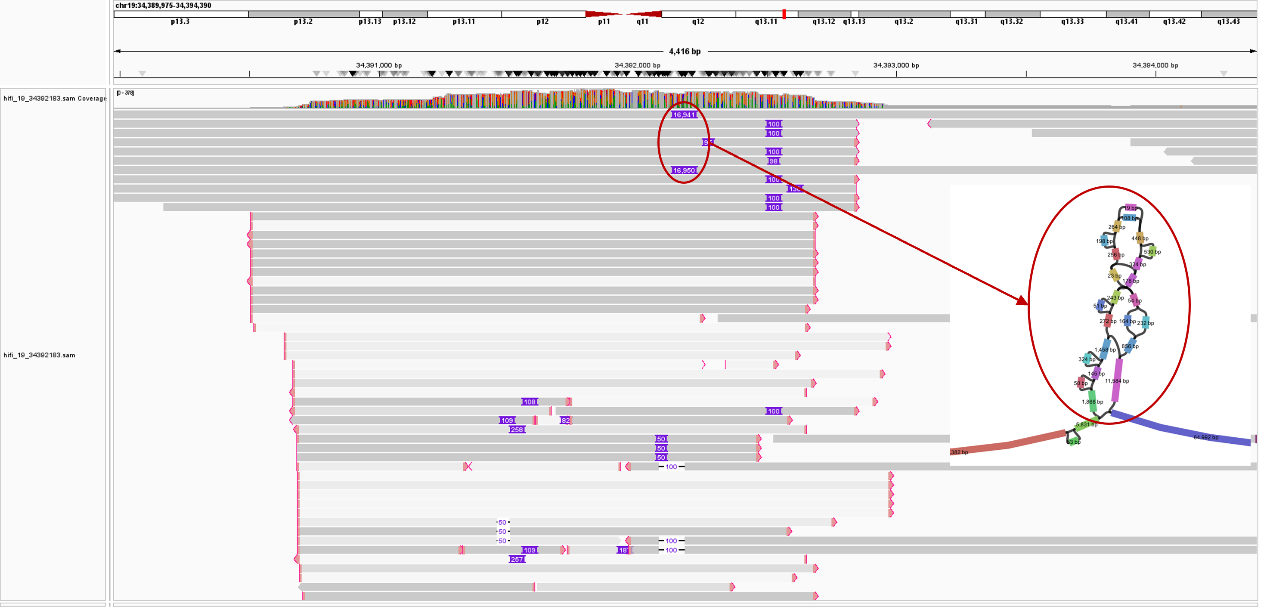

**Supplementary Fig. 18. Read and pangenome graph evidence for a *GPI* insertion.** The genome browser view shows read alignments at the *GPI* locus in HG002. The red circle highlights insertion evidence in the read alignments, and the arrow links it to the corresponding local pangenome graph representation. SVTP correctly genotyped this insertion in the targeted comparison.

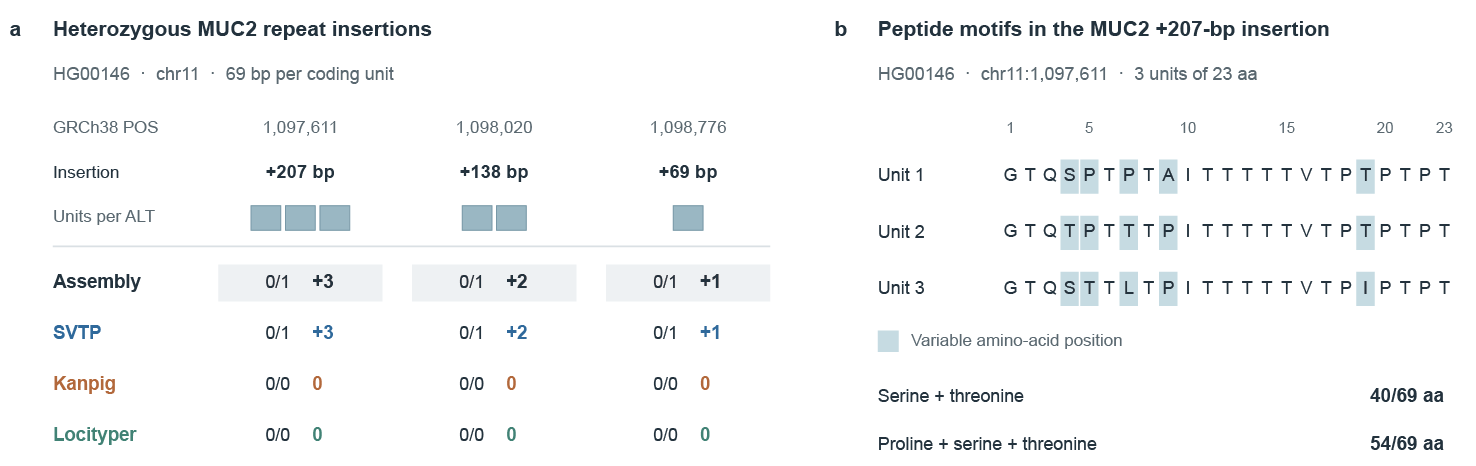

**Supplementary Fig. 19. *MUC2* coding repeat insertions in HG00146.** Panel a compares assembly-derived genotypes and repeat gains with calls from SVTP, Kanpig and Locityper at three heterozygous insertions of 207, 138 and 69 bp. These alleles add three, two and one 69-bp coding repeat units, respectively. Panel b aligns the three 23-amino-acid units of the 207-bp insertion and highlights positions that vary among units.

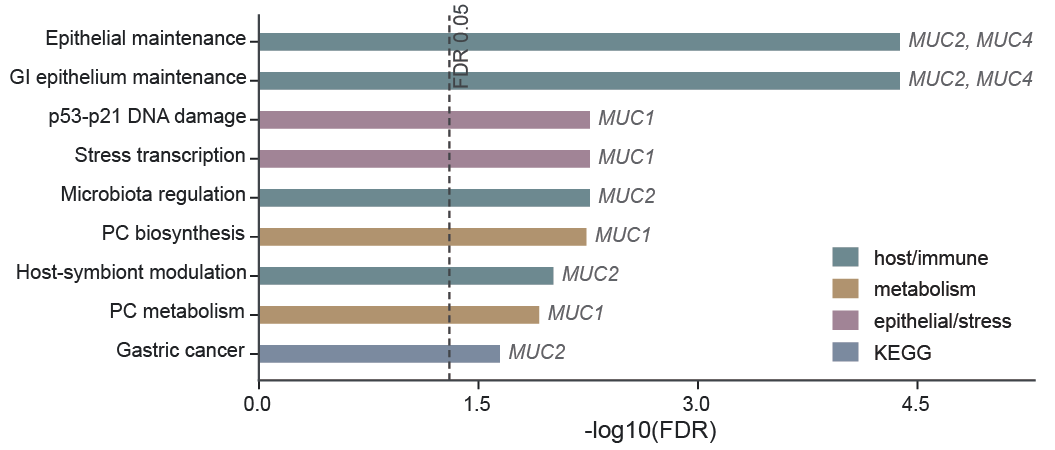

**Supplementary Fig. 20. Functional annotations of mucin SVs resolved only by SVTP.** Bars show functional terms associated with mucin genes for which SVTP alone produced assembly-concordant SV genotypes. The horizontal axis shows the negative base-10 logarithm of the false discovery rate (FDR), with the dashed line marking FDR = 0.05. Labels identify the contributing mucin genes, and colors indicate the functional categories. PC denotes phosphatidylcholine.

Supplementary Note. Commands used

1. Command lines for each genotyper

SVTP (v1.1)

single-sample mode:

*svtp --working_dir /path/to/output --vcf /path/to/sample.vcf --bam /path/to/sample.bam --ref /path/to/ref.fa --gfa /path/to/pangenome.gfa --bubble /path/to/pangenome_bubble.bed -t 16*

multi-sample mode:

*svtp --mode multi-sample --vcf /path/to/sample.vcf --bam-list /path/to/samples_list.tsv --working_dir /path/to/output --vcf /path/to/sample.vcf --ref /path/to/ref.fa --gfa /path/to/pangenome.gfa --bubble /path/to/pangenome_bubble.bed -t 16*

Kanpig (v1.0.1)

*kanpig gt --input /path/to/sample.vcf --reads /path/to/sample.bam --reference /path/to/ref.fa --out /path/to/out.vcf -t 16*

SVJedi-graph (v.2.1)

*python ./svjedi-graph.py -v /path/to/sample.vcf -r /path/to/ref.fa -q /path/to/sample.fasta -p /path/to/output -t 16*

Sniffles (v2.3.3)

*sniffles --input /path/to/sample.bam --genotype-vcf /path/to/sample.vcf --vcf /path/to/out.vcf -t 16*

cuteFC (v1.0.0)

*cuteFC /path/to/sample.bam /path/to/ref.fa /path/to/out.vcf /path/to/out -Ivcf /path/to/sample.vcf -t 16*

Locityper (v1.6.1)

*locityper genotype /path/to/sample.bam -r /path/to/ref.fa -p locityper_work/db -d locityper_work/gts -@16*

2. Command lines of genotyping eval

*bgzip /path/to/variants.vcf && tabix /path/to/variants.vcf.gz;*

*truvari bench -f /path/to/ref.fa -b /path/to/ground_truth.vcf.gz -o /path/to/tools --passonly --sizemin 50 --sizefilt 50 --sizemax 10000 -c /path/to/variants.vcf.gz --includebed /path/to/include.bed*

3. Command lines for reads down-sample

HiFi-20×*: samtools view -@ 64 -bS -s 0.417 /path/to/sample.bam >/path/to/sample_20×.bam*

HiFi-10×*: samtools view -@ 64 -bS -s 0.208 /path/to/sample.bam >/path/to/sample_10×.bam*

HiFi-5×*: samtools view -@ 64 -bS -s 0.104 /path/to/sample.bam >/path/to/sample_5×.bam*

ONT-20×*: samtools view -@64 -bS -s 0.426 /path/to/sample.bam >/path/to/sample_20×.bam*

ONT-10×*: samtools view -@64 -bS -s 0.213 /path/to/sample.bam >/path/to/sample_10×.bam*

ONT-5×*: samtools view -@64 -bS -s 0.106 /path/to/sample.bam >/path/to/sample_5×.bam*

4. Command lines for SV caller

SVPG (v1.4.1)

*SVPG call --working_dir /path/to/output --bam /path/to/sample.bam --ref /path/to/ref.fa -*

*-gfa /path/to/pangenome.gfa -s {min_support} -t 16*

Sniffles2 (v2.3.3)

*sniffles --input /path/to/sample.bam --vcf /path/to/output.vcf -t 16*

cuteSV (v2.1.1)

HiFi:

*cuteSV /path/to/sample.bam /path/to/ref.fa /path/to/output/output.vcf /path/to/output -s*

*{min-support} --genotype -t 16 --max_cluster_bias_INS 1000 --diff_ratio_merging_INS 0.9 --*

*max_cluster_bias_DEL 1000 --diff_ratio_merging_DEL 0.5*

ONT:

*cuteSV /path/to/sample.bam /path/to/ref.fa /path/to/output/output.vcf /path/to/output -s*

*{min-support} --genotype -t 16 --max_cluster_bias_INS 100 --diff_ratio_merging_INS 0.3*

*max_cluster_bias_DEL 100 --diff_ratio_merging_DEL 0.3*

DeBreak (v1.2)

*Debreak --bam /path/to/sample.bam --outpath /path/to/output --ref /path/to/ref.fa --poa --*

*rescue_large_ins --rescue_dup -t 16*

Dipcall (v0.3)

*dipcall.kit/run-dipcall prefix /path/to/ref.fa /path/to/pat.fa.gz /path/to/mat.fa.gz > /path/to/prefix.mak && make -j2 -f /path/to/prefix.mak*

The “min-support” parameter of minimum supporting reads note: For the HG002 sample’s HiFi 48×/20×/10×/5× data, “min-support” were set to 4/2/1. For the HG002 sample’s ONT 47×/20×/10×/5× data, “min-support” were set to 10/4/3/2.
